# A genomic surveillance platform and high-precision typing schemes for *Vibrio cholerae* and its pandemic lineage

**DOI:** 10.64898/2026.12.02.770752

**Authors:** Avril Coghlan, Corin A. Yeats, Matthew J. Dorman, Amber Barton, Mathew A. Beale, Sina Shalaby, Anne L. Bishop, Lia Bote, Adrián Cazares, Sam Dougan, Florent Lassalle, Stephanie W. Lo, Mailis Maes, Stephanie McGimpsey, Jolynne Mokaya, Evan P. Naughton, Vignesh Shetty, Nisha Singh, Alyce Taylor-Brown, David M. Aanensen, Nicholas R. Thomson

**Affiliations:** Parasites and Microbes Programme, Wellcome Sanger Institute, Wellcome Genome Campus, Hinxton, Cambridgeshire, UK; Centre for Genomic Pathogen Surveillance, Pandemic Sciences Institute, Nuffield Department of Medicine, University of Oxford, Oxford, Oxfordshire, UK; Department of Microbiology, Moyne Institute of Preventive Medicine, School of Genetics and Microbiology, Trinity College Dublin, Dublin, Ireland; School of Mathematical and Statistical Sciences, College of Science and Engineering, University of Galway, Galway, Ireland; School of Life Sciences, University of Warwick, Coventry, UK; European Molecular Biology Laboratory-European Bioinformatics Institute, Wellcome Genome Campus, Hinxton, Cambridgeshire, UK; London School of Hygiene and Tropical Medicine, London, UK

**Keywords:** *Vibrio cholerae*, cholera, 7PET, lineages, sublineages, *Vibrio*, genomics, sequencing, nomenclature, surveillance, platform, epidemic, pandemic, genome diversity, transmission, antimicrobial resistance, AMR, report cards, Pathogenwatch, Vibriowatch, global, Geno7PET, PopPUNK

## Abstract

*Vibrio cholerae* was responsible for 1.9 million cholera cases and >17,300 deaths in 2023-2025. Genomic surveillance has revealed that major outbreaks since 1961 are linked to a *V. cholerae* lineage called 7th Pandemic El Tor (7PET), highlighted as high-risk by the WHO Global Task Force on Cholera Control. Tracking this epidemic lineage using high resolution genome data has provided insights on spatiotemporal spread and antimicrobial resistance (AMR), crucial for ending the current cholera pandemic. We present a comprehensive set of analytics and typing methods with delivery through the Pathogenwatch platform (https://pathogen.watch/), built on a curated collection of 6014 *V. cholerae* genomes with rich metadata, spanning 7PET and the species. We include tools for predicting virulence and AMR, and species-wide lineage and 7PET sublineage assignment, mapped to nomenclature used in public health (a PopPUNK database and the Geno7PET tool). These outputs can be used to create genetic report cards for highlighting risks to policymakers. Analysis of the dataset revealed increasing AMR to WHO-recommended antimicrobials, differing between sublineages and geographies. By accurately identifying 7PET, its sublineages, AMR and virulence determinants, we deliver a resource to empower public health experts to integrate genomics into cholera surveillance and control.

## Introduction

Cholera, a disease characterised by acute watery diarrhoea, can kill within hours if left untreated^1^. Since the 1960s, the highly clonal 7PET (Seventh Pandemic El Tor) lineage of *Vibrio cholerae* has spread globally from the Bay of Bengal in three overlapping waves, causing the current (7th) cholera pandemic^2,3^. In 2025 alone, it was responsible for >614,000 reported cases^4^. The impact of cholera globally and the risk that 7PET represents is reflected in the World Health Organisation (WHO) Global Task Force on Cholera Control’s (GTFCC’s) surveillance guidance, which defines cholera as diarrhoeal disease caused by 7PET^5^. Given this, and the GTFCC’s ambitious target to reduce cholera deaths by 90% and eliminate the disease in 20 countries by 2030^6^, there is a fundamental epidemiological need to have precise definitions for *V. cholerae* lineages and accurate methods for identifying them.

Importantly, as well as the high-risk epidemic 7PET lineage, the *V. cholerae* species also includes many other ‘non-7PET’ lineages. When using a restricted number of genetic and phenotypic markers, these can be mistaken for 7PET, yet have very different disease potentials and span huge genetic diversity^7^, suggestive of different evolutionary drivers of selection. Most non-7PET lineages are not linked to epidemic disease in humans, the exception being the Classical lineage, an epidemic lineage historically responsible for the sixth pandemic but now rare^8^. Most other non-7PET lineages are only linked to sporadic infections^9^ or in some instances, such as lineages L3b and L9, small outbreaks of ∼10-100 cases with distinct phylogeographies^10–13^.

*V. cholerae* isolates are traditionally classified based on the lipopolysaccharide O-antigen (i.e. serogrouping), as well as the presence or absence of key virulence traits according to WHO guidelines^14^. Strains with epidemic potential are considered those that carry the cholera toxin (*ctx*) genes and are serogroup O1 or O139 (to account for 7PET serogroup O139 isolates, which circulated between 1992-2015^15^). This is underpinned by extensive evidence showing the O1 antigen to be critical for survival of *V. cholerae* in the human small intestine^16^ and cholera toxin (Ctx) to be the principal virulence determinant for choleraic diarrhoea^17,18^. However, whilst there are 188 known non-O1/O139 serogroups found across the species in non-7PET lineages^19^, both the O1 gene cluster and *ctx* genes are found to be widely dispersed across non-7PET lineages^7,12^. Therefore, given that non-7PET lineages are ‘low risk’ for causing large outbreaks, O1 and Ctx are not reliable epidemiological or phylogenetic markers for epidemic risk for surveillance and disease prevention, even if they are effective at confirming that large outbreaks of diarrhoeal disease are cholera.

Since there are no reliable unique genetic or phenotypic markers for 7PET, whole genome sequencing (WGS) is the most accurate method for identifying 7PET. Furthermore, WGS data provide rich insights into cholera epidemiology that are informative for cholera control^20–27^. Despite this there is a pressing need for easy-to-use and free computational tools that enable laboratories with limited bioinformatics support to exploit WGS data to answer questions relevant to cholera research and public health. For example, identifying the 7PET sublineage(s) of an outbreak can provide insights into cholera spread/persistence and antimicrobial resistance (AMR) profiles: a matter of high concern with the highly resistant AFR13/T13 sublineage of 7PET spreading across the Middle East and Africa^23–25,28^.

Considering the entire *V. cholerae* species, the classification of genomes into precise lineages (e.g. 7PET, L3b, etc.) is complicated by multiple conflicting naming systems^2,7,10,13,29,30^ and a lack of robust, systematic bioinformatics approaches for identifying and naming new *V. cholerae* lineages. Considering just 7PET, whilst the Vibecheck tool^27^ classifies African 7PET genomes into named African sublineages of 7PET, most approaches for classifying 7PET genomes^31–34^ have not been mapped to the names used by public health experts for discrete 7PET sublineages^21,35–43^, potentially creating confusion, and risks associated with sublineage misassignment. Further, apart from Vibecheck for classifying African 7PET genomes^27^, classification of newly sequenced 7PET genomes into existing or new sublineages is non-trivial, requiring phylogenetic analysis of new genomes together with an extensive dataset representing known sublineages. Indeed, in addition to bioinformatics tools, to understand if one has captured an emerging sublineage (or lineage), or one that has persisted or been seen before elsewhere, requires contextual genomes and complete and accurate metadata for *V. cholerae* isolates.

To address these challenges, we developed a curated representative genome dataset of over 6000 high-quality genomes and bespoke analytics useful to the cholera community through the Vibriowatch project, which are accessible and delivered through the Pathogenwatch platform (https://pathogen.watch)^44–47^. Here we provide easy-to-use access to bioinformatics for predicting virulence and AMR in *V. cholerae*; for *V. cholerae* lineage and 7PET sublineage assignments using new extensible schemes mapped to nomenclature used in public health; and for genomic clustering analyses for studying cholera spread. In addition, we provide a manually curated dataset of 6014 high-quality *V. cholerae* genomes with metadata (referred to as the ‘Vibriowatch 6014-genome dataset’), for use as contextual genomes. We aim to empower clinicians and microbiologists to use genomics to answer questions relevant to cholera public health, and to facilitate private data sharing and collaboration on cholera genomics.

## Results

Global dataset of V. cholerae genomes and metadata.

To create a dataset encompassing the known diversity of *V. cholerae,* including key contextual genomes that will enable cholera public health experts and academics to carry out genomic analyses of outbreak origins, cholera spread, and fundamental biology, we collated 6014 high-quality genomes from studies published up until October 2023 (126 publications; **Supplementary Table 1A**; see **Methods**). To ensure high sequence quality and exclude contaminated assemblies, we checked assembly size, contiguity and GC content were within the expected ranges for *V. cholerae* (see **Methods**). We curated metadata for these isolates from the primary publications, including place and date of collection, sources (e.g. clinical or environmental), and laboratory phenotypes including serogroup, serotype, and antimicrobial susceptibility test (AST) results where available. To maintain data generators’ right to first publication, we restricted the data to published genomes^48^. This dataset is, to our knowledge, the most comprehensive and high-quality collection of *V. cholerae* genomes and their metadata to date.

As part of the ‘Vibriowatch’ project, we released this data in the Pathogenwatch platform (https://pathogen.watch)^44–47^ as a collection of high-quality data and tools for cholera genomic data analysis (see below; https://pathogen.watch/genomes/666-vibrio-cholerae/vibriowatch-6014). From within the full 6014-genome dataset we created a set of Pathogenwatch ‘collections’^44–47^. Each ‘collection’ is a group of genomes and corresponding bioinformatics analysis results focussed on a particular region or outbreak (60 collections: **Supplementary Table 1A**).

As may be expected given the focus on outbreaks and disease, most of the publicly available genomes and in turn the 6014 genomes were from clinical or human sources (4588/6014; 76.3%), with just 392/6014 (6.5%) taken from environmental samples. The remaining 17.2% either had no source given in the original papers (237/6014; 3.9%), or had more precise descriptions (e.g. birds 0.5%, blood 0.1%, etc.; **Figure 1C**; **Supplementary Table 1B, C**). The 6014 isolates were collected from 108 countries (**Supplementary Figure 1**; **Figure 1A**), with 42.3% of isolates (2541/6014) from the WHO’s South-East Asian Region, 21.2% (1274/6014) from the WHO’s Region of the Americas, 18.3% (1103/6014) from the African Region, 7.0% (423/6014) from the Eastern Mediterranean Region, 6.5% (388/6014) from the Western Pacific Region, and 4.5% (272/6014) from the European Region. The isolates were collected between 1916-2023, spanning the entire pre-7th pandemic and pandemic era, with 31.3% from the 1970s-1990s, 26.2% from the 2000s, and 37.3% from the 2010s-2020s (**Figure 1B**). Only 1.7% (*n*=103) of isolates predate 1970.

**Figure 1.**
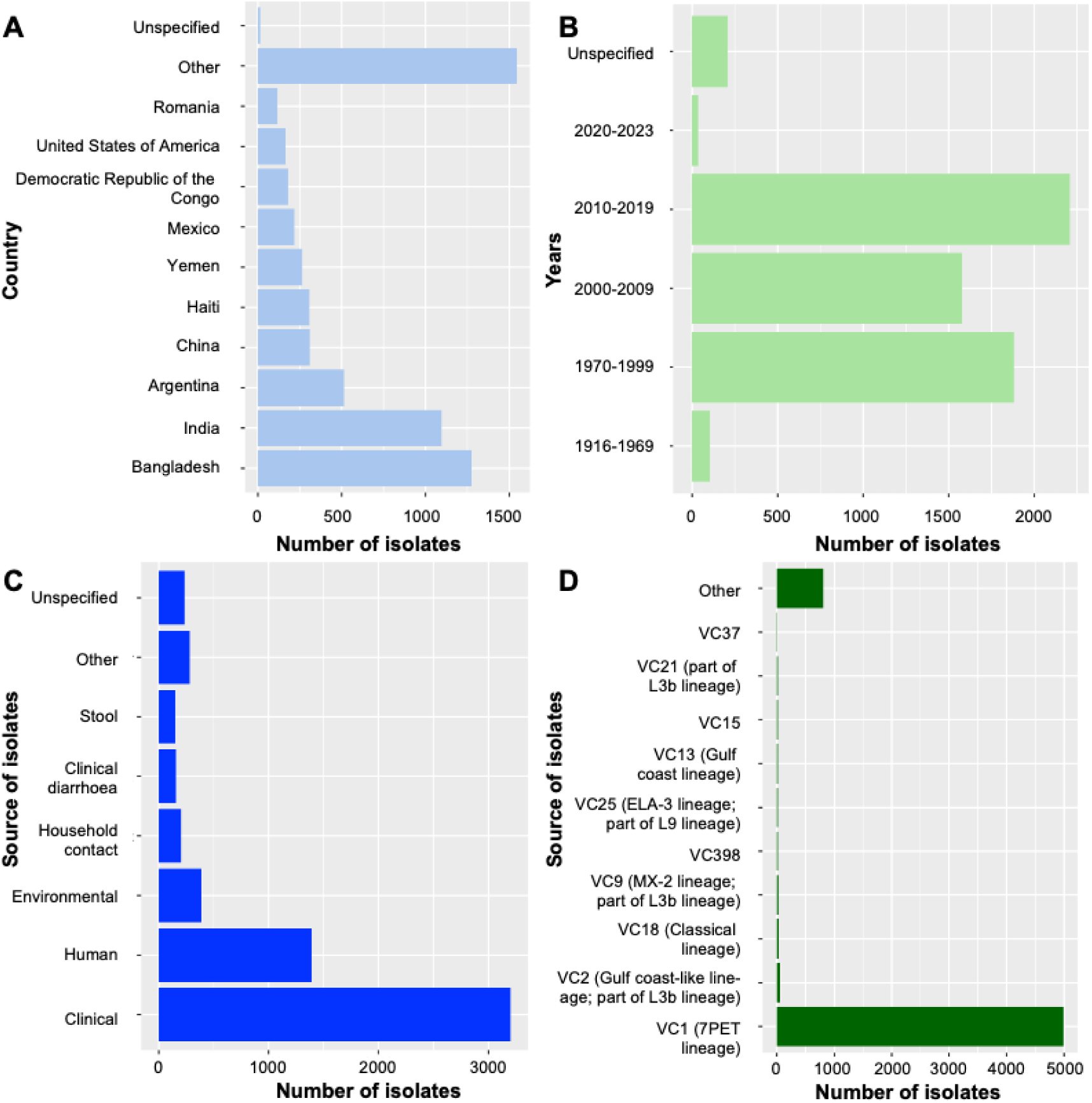
Key curated metadata (A: country, B: year, C: source) and lineages (D) for our 6014-genome dataset. In **(C)**, for simplicity we have merged some categories in the original published metadata (e.g. ‘human’ and ‘human (traveller)’). Note however that we did not merge ‘human’ (which may include asymptomatic individuals) and ‘clinical’ (symptomatic individuals) sources. For **(D)**, lineages were identified using our PopPUNK^49^ database (discussed below). The 6014 genomes include 108 that we have identified as likely belonging to the recently recognised species *V. paracholerae* and *V. tarriae*^50,51^ (see below), included within ‘Other’ in panel **(D)**.

The majority of genomes (4842/6014; 80.5%) were from studies investigating large outbreaks (considered here as ≥100 cases), and/or India or Bangladesh (**Supplementary Table 1A**), two countries located at the primary global source for 7PET and global waves of cholera epidemics^2,3^. Reflecting the differences in disease potential between lineages, and public health priorities, 82.9% (4988/6014) of genomes in this collection belong to the 7PET lineage (identified using PopPUNK^49^; see below and **Methods**; **Figure 1**), of which a similar fraction (81.8%; 4922/6014) belong to 7PET sequence types in the *V. cholerae* MLST scheme^29,32^ (ST69: 4796 genomes; ST515: 126; **Supplementary Table 1C**).

### Classifying V. cholerae genomes into lineages and sublineages

PopPUNK^49^ has been used successfully to classify species of a similar diversity, such as *Streptococcus pneumoniae*^52^ and *Escherichia coli*^49^, into robust operational taxonomic units. Moreover, given that some isolates initially thought to be divergent members of the *V. cholerae* species have recently been reclassified as novel species, *V. paracholerae* and *V. tarriae*^50,51^ (**Figure 2**), we built a PopPUNK database to provide a robust genetic framework to classify *V. cholerae* into lineages and differentiate it from these new species (see **Methods**). In total, 99 (1.6%) of our 6014 genomes were reclassified as *V. paracholerae* and nine (0.1%) as *V. tarriae* (**Supplementary Figure 2**; **Supplementary Table 2A**). We have incorporated the ability to detect *V. paracholerae* and *V. tarriae* into the Speciator tool (Yeats, C. *et al* 2026, manuscript in preparation) in Pathogenwatch (https://pathogen.watch; see **Methods**), along with a PopPUNK database of lineages that we describe below (also available as a standalone tool; https://www.bacpop.org/poppunk-databases/).

**Figure 2.**
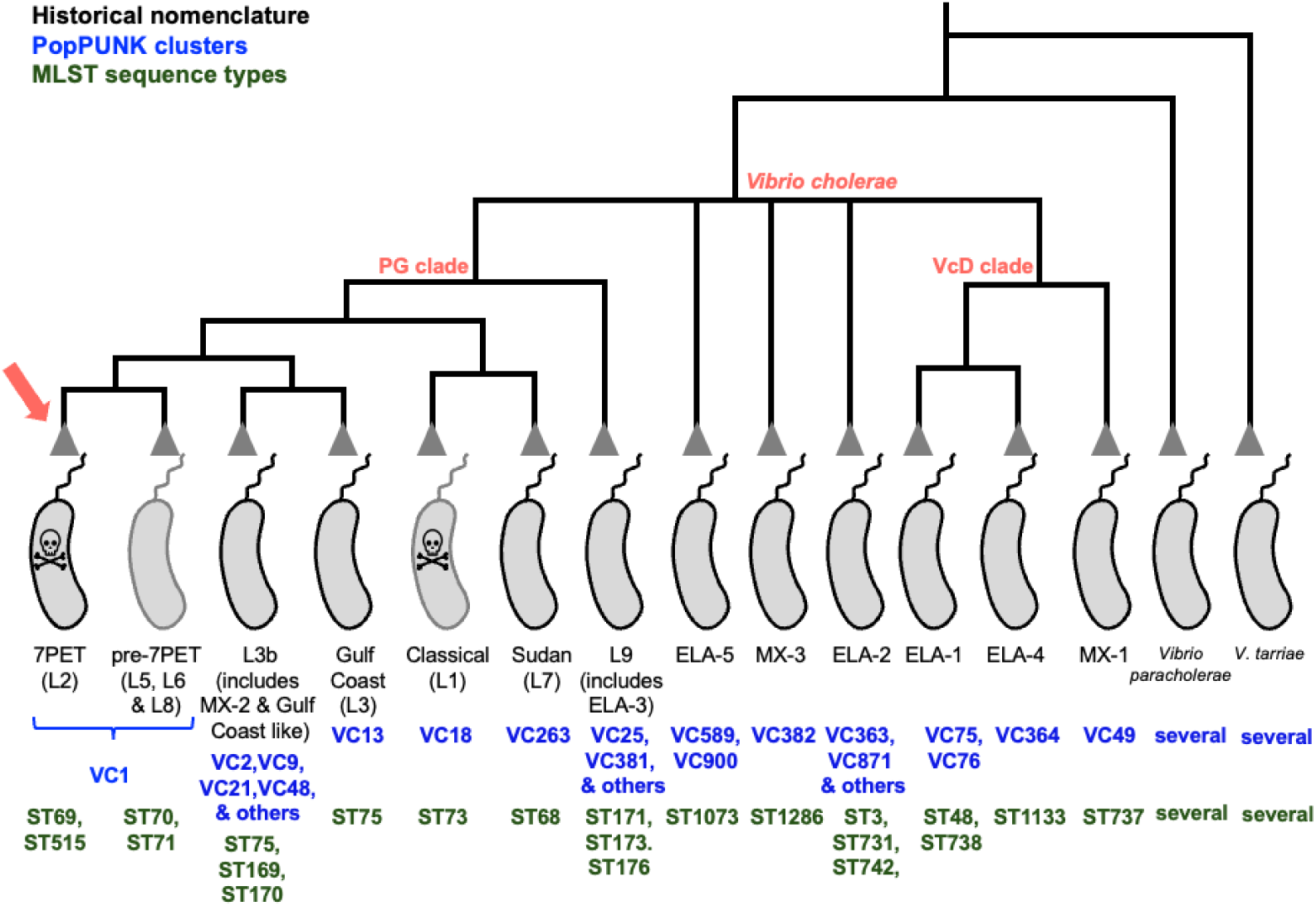
Illustration of known lineages of *V. cholerae* and their corresponding PopPUNK clusters. Historical names for lineages^2,7,10,13,30^ are shown in black text; their most common corresponding PopPUNK clusters in blue text; and their most common corresponding MLST sequence types in the Octavia *et al* 2013^29^ scheme in green text. This tree is the consensus cladogram of published phylogenetic trees^7,10,13,23,50,51^ and our own phylogenetic tree (**Supplementary** Figure 3). Branch lengths are not meaningful. The current pandemic lineage (7PET) is highlighted with a red arrow. Isolates basal to the 7PET lineage (identified from Domman *et al* 2017^7^) are dubbed ‘pre-7PET’ here. Extinct or nearly extinct lineages are depicted with a grey outline, and toxigenic lineages with a symbol for ‘toxic’. For additional detail on phylogenetic relationships between PopPUNK clusters that correspond to the L3b and L9 lineages and are represented in our 6014-genome dataset, see **Supplementary** Figure 3. Two large named *V. cholerae* clades are labelled: the ‘Phylocore Genome’ (PG) clade^53^ and the ‘VcD’ clade^23^. *V. paracholerae* and *V. tarriae* have recently been recognised to be separate species^50,51^.

Whilst 7PET and Classical are discrete lineages within the species phylogeny, the nomenclature for the remaining lineages across the species is not well defined and at times contradictory^2,7,10,13,29,30^. Maximising the use of our curated data necessitated the development of computationally efficient, standardised and extensible approaches to classifying *V. cholerae* genomes into robust phylogenetically informed clusters that form the basis of two nested naming conventions: one for the whole species considering the full breadth of its genomic diversity; the other nested within this species scheme to define fine-scaled sublineages within the 7PET pandemic lineage (see Geno7PET below).

To define species-wide lineages, we optimised and built a comprehensive PopPUNK database based on our 6014-genome dataset and 19,358 publicly available genomes including unpublished and published data (see **Methods**; **Supplementary Figure 2**). PopPUNK defined 1,869 clusters, VC1 to VC1869, with VC1 corresponding to 7PET and being the most frequent (see tree of all clusters at https://microreact.org/project/vibriocholeraepoppunk; **Supplementary Methods**). As expected, our 6014-genome dataset includes a subset of this diversity: PopPUNK classified 4988 (82.9%) of our 6014 genomes as 7PET (VC1), and the remaining 1026 genomes (17.1%) to 551 non-7PET clusters (**Figure 1D**), of which 77 were *V. paracholerae* clusters, 9 *V. tarriae*, and 40 corresponded to previously named *V. cholerae* lineages (**Figure 1D**; **Supplementary Table 3A**, **H**; **Supplementary Table 2A**). Of the 551 non-7PET clusters, 450 (81.7%) were represented by just one genome in our 6014-genome dataset. By including unpublished data when building our PopPUNK database, we have captured additional diversity that will maximise its future utility: when we group PopPUNK clusters into broader ‘superclusters’ (see **Methods**), our PopPUNK database spans 614 superclusters, of which just 249 (40.6%) are represented by our 6014 genomes.

To relate this to alternative typing schemes for *V. cholerae*, we compared this core genome approach with the 7-gene-based multi-locus sequence typing (MLST)^29^ commonly used for *V. cholerae*. This showed there was a one-to-one correspondence between PopPUNK clusters and MLST sequence types (**Supplementary Table 3A**, **B**). For example, VC18 (Classical lineage) corresponds to ST73, VC9 (MX-2^7^) to ST170, and VC263 (Sudan lineage^13^) to ST68.

However, for 23 sequence types PopPUNK provided greater discriminatory power for discovering true novelty; for example, distinguishing between two lineages that are both ST75: Gulf Coast lineage^7^ (VC13; not part of L3b) and Gulf Coast-like lineage^30^ (VC2; part of L3b) (**Supplementary Table 3C**). Furthermore, as expected due to it being based on whole genome data rather than just 7 genes, PopPUNK appears to be more robust to sequencing errors and mutations. Firstly, MLST splits 15 PopPUNK clusters into two sequence types each (**Supplementary Table 3D**), which is misleading because these PopPUNK clusters contain extremely closely related isolates. Secondly, considering all 7PET in our 6014-genome dataset, 1.0% (51/4988) of PopPUNK VC1 isolates are assigned to novel MLST sequence types, likely reflecting sequencing errors (**Supplementary Table 1B**).

### Geno7PET: an extensible, phylogenetically informed SNP-based genotyping framework

While PopPUNK classifies 7PET isolates into cluster VC1 (corresponding to MLST ST69/ST515), multiple sublineages within 7PET have been described, with sometimes confusing overlapping and redundant nomenclature^21,36–38,41,54^, often linked to geographies or individual transmission events rather than forming a systematic naming convention useful for both research and public health. For example, sublineage BD-1 (‘Bangladesh-1’)^41^, found in South Asia, has been named ‘Asian lineage 2’^36^, ‘Bangladesh clade A’^37^, ‘Dhaka lineage B1’^55^, ‘Pakistan subclade PCS-2’^56^, or ‘Nepal-2, -3 and -4 clusters’^57^; and intercontinental transmissions of BD-1 have spawned descendant sublineages outside Asia such as AFR13/T13^21^. Furthermore, 7PET is a clonally expanding lineage, for example, isolates collected between 2013 and 2023 differ by a median of just 81 core genome SNPs (**Methods**). Hence, to be coherent and future proof, a classification scheme for 7PET needs to be phylogenetically informed and sensitive to subtle variations in sequence.

We considered prior work, including the SNP-based approach, ‘GenoTyphi’, for differentiating sublineages of the highly clonal *Salmonella* Typhi^58,59^. Inspired by GenoTyphi, we developed a classification scheme for 7PET, ‘Geno7PET’, based on 307 discriminatory SNPs chosen to represent key nodes in the 7PET phylogeny (**Figure 3**; **Supplementary Table 4B**). The SNPs were identified based on 2598 genomes with curated sublineage information, from 89 countries (see **Methods**; **Supplementary Table 4A**). Geno7PET provides an easy-to-understand naming and classification scheme that unites historical nomenclature (**Figure 3**). The scheme includes the three major waves of 7PET^2^, and has an enhanced focus on sublineages within wave 3, which have caused most recent outbreaks. Geno7PET classifies wave 3 as class 3.1 (**Figure 3**), its descendants as 3.1.*x* (e.g. BD-1 as 3.1.1); and their descendants as 3.1.1.*y* (e.g. AFR13/T13 as 3.1.1.1). Unlike previous typing schemes used for 7PET^27,31–34^, each sublineage is assigned an extensible classification (e.g. 2.1.4 for T10/AFR10; **Figure 3**), to take account of the ongoing diversification of some sublineages (e.g. T10/AFR10^60^; **Supplementary Figure 4**). Thus, just as GenoTyphi has been extended by its maintainers over time^59^, this will allow new sublineages (e.g. 2.1.4.1, 2.1.4.2, etc.) to be added to Geno7PET in future.

**Figure 3.**
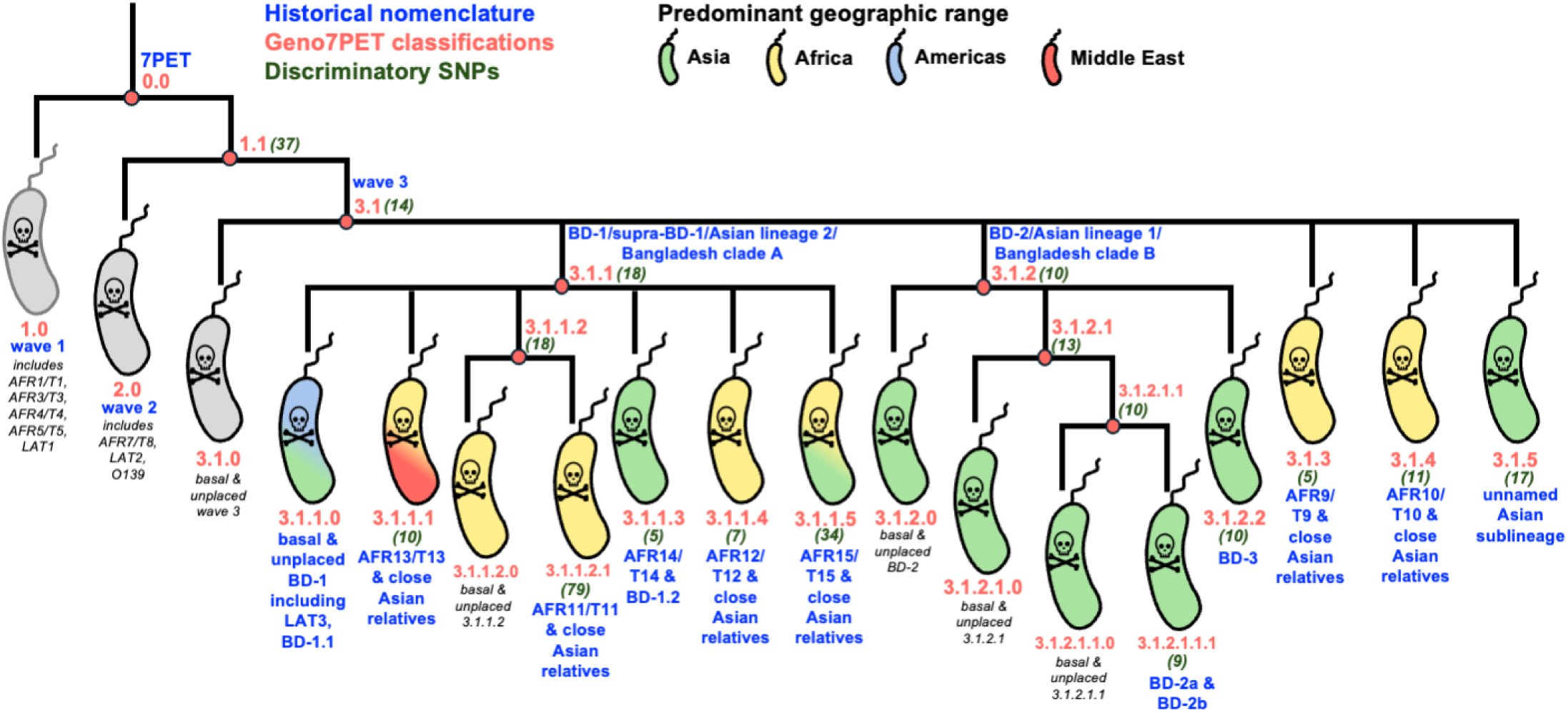
A hierarchical SNP-based genotyping scheme (‘Geno7PET’) for the 7PET sublineage of *Vibrio cholerae*. The cladogram describes the genotypic relationships between significant branches in the 7PET tree (note branch lengths are not meaningful, and see **Supplementary** Figure 7 for the true phylogeny). Geno7PET classifications are shown in red text alongside variations of the historical nomenclature in blue text (from^2,21,35–37,39–43,61^). The number of discriminatory SNPs for each sublineage/clade is shown in green text. These 307 discriminatory SNPs, which are listed in **Supplementary Table 4B**, were identified from the genomes in **Supplementary Table 4A** using strain N16961^62^ as a reference genome. Similar to GenoTyphi^58,59^, genomes that lack discriminatory terminal SNPs are put into Geno7PET classes ending in ‘.0’; for example, isolates that have discriminatory SNPs for class 3.1.1, but lack discriminatory SNPs for 3.1.1.1, 3.1.1.2, 3.1.1.3, 3.1.1.4 or 3.1.1.5, are placed in Geno7PET class 3.1.1.0 (**Supplementary** Figure 8; see **Methods**). Where the exact relationships between sister classes (e.g. between wave 3 sublineages such as AFR9/T9, AFR10/T9 and supra-BD1 within class 3.1) was unclear based on our phylogenetic analyses (**Supplementary** Figure 7) and/or appeared to be of limited public health significance, we did not attempt to resolve their relationships but instead represented the relationship as a multifurcation. The predominant geographic range (Africa/Asia/Americas/Middle East) of the sublineages (based on our 6014-genome dataset and recent publications^27,40,42,61^) is indicated by the fill colour of the vibrios, where grey means there is no dominant geographic range.

We developed an algorithm (4.1 seconds/genome) for classifying 7PET assemblies to Geno7PET classes (**Supplementary Figure 5**; see **Methods** for details), for use either within Pathogenwatch (https://pathogen.watch) or as a standalone tool (https://github.com/avrilcoghlan/geno7PET). The algorithm first searches the assembly for the 100-bp flanking regions of each discriminatory SNP. It next assigns the assembly to all Geno7PET classes for which it finds ≥50% of the class’s discriminatory SNPs. It then checks whether the assigned classes are consistent with their relationships in the hierarchy (**Figure 3**), e.g. if an assembly is assigned to 3.1.1.1, it should also be assigned to 3.1.1, 3.1 and 1.1 (**Supplementary Figure 5**; **Supplementary Figure 6**). The final classification for the assembly is its most precise assignment within the hierarchy, e.g. 3.1.1.1. Geno7PET is accurate based on both the training set (100.0% accuracy; **Supplementary Table 5A**), and an independent test set of 1511 genomes (99.9% accuracy; 1510/1511; **Supplementary Table 5B**, **C**). Importantly, for African sublineages it agrees with Vibecheck, a tool used in a large-scale genomic analysis of African cholera outbreaks^27^ (100%; 663/663; **Supplementary Table 5B**, **C**).

### Spread of epidemic cholera sublineages and divergence in their antimicrobial resistance

Combining new genomes with contextual genomes from the Vibriowatch 6014-genome dataset within Pathogenwatch (https://pathogen.watch/) enables investigation of outbreak sources and of cholera spread (see tutorial: https://vibriowatch.readthedocs.io). For example, we analysed 34 genomes for isolates collected in Lebanon in 2022^25^ alongside 225 locally relevant *V. cholerae* genomes from Yemen (2018-2019)^23^. Most Yemen genomes (210/225; 93.3%) belonged to PopPUNK cluster VC1 (7PET) and Geno7PET class 3.1.1.1 (AFR13/T13), the remainder being non-7PET. Uploading the 34 Lebanon genomes to Pathogenwatch showed that 31/34 Lebanese isolates belonged to Geno7PET class 3.1.1.5 (AFR15/T15 and the closely related South Asian clone that caused Pakistan’s 2022 outbreak^42^), while 3/34 belonged to class 3.1.1.1 (AFR13/T13). These findings indicate two independent introductions of discrete 7PET sublineages into Lebanon, consistent with Abou Fayad *et al* 2024^25^.

For 7PET, sequencing from major outbreaks over time has provided important insights into sublineages’ circulation and disease burden^22–27^. Although previously common, wave 2 sublineages were thought to have become rare^3,8,38^ but were surprisingly reported from Malaysia in 2019-2020^63^. When we classified 7PET genomes in our 6014-genome dataset using Geno7PET (**Supplementary Table 4C**), our dataset included few recent wave 2 isolates, the most recent being from South Korea in 2016^64^. However, absence of more recent wave 2 isolates in our 6014-genome dataset likely reflects its lack of isolates from recent outbreaks in South East Asia (**Supplementary Figure 1**; **Supplementary Table 1E**). Our analysis indicates that since 2016 seven wave 3 sublineages have predominated outside South East Asia: AFR10/T10 (3.1.4) in the Democratic Republic of the Congo and nearby countries; BD-2a/2b (3.1.2.1.1.1) in Bangladesh; AFR15/T15 (3.1.1.5) in Southern Africa; AFR12/T12 (3.1.1.4) in West Africa; BD-1.2 in Bangladesh/India (3.1.1.3); AFR13/T13 (3.1.1.1) in Eastern/Southern Africa and the Middle East; and LAT3/BD-1.1 (3.1.1.0) in Haiti and Bangladesh/India (**Supplementary Figure 9**). AFR9/T9 and AFR11/T11 are rare, with the most recent isolates from 1993 and 2002.

While 7PET is highly clonal, its sublineages have evolved differences in antimicrobial resistance (AMR)^2,23^. Antimicrobial therapy is used for severely ill patients, with the WHO recommending doxycycline, azithromycin, or ciprofloxacin^65^, so increasing AMR is a concern^23,24,66,67^. To support accurate AMR phenotype prediction for *V. cholerae* in Pathogenwatch, and enable us to investigate differences in AMR between current 7PET sublineages (see below), we curated 63 *V. cholerae* AMR genes and six AMR mutations (including all common in 7PET) and also curated genotype-to-phenotype prediction rules (**Supplementary Table 6A**, **B**; see **Methods**). Pathogenwatch’s AMRSearch tool uses this curated set to predict AMR genes, mutations and phenotypes from *V. cholerae* genomes (**Supplementary Table 6A**, **B**; **Methods**). This is important because some genes, such as the chloramphenicol resistance gene *catB9*, are poorly expressed in 7PET and have limited effects on phenotypic resistance^35,68^. Comparing our predicted AMR phenotypes to curated antimicrobial susceptibility test (AST) phenotypes for 7PET isolates in our 6014-genome dataset, AMRSearch showed prediction sensitivities of 96.1% (49/51 isolates), 99.2% (132/133) and 99.0% (99/100) for doxycycline, azithromycin, and ciprofloxacin, respectively.

Across our 6014-genome dataset it is clear that the frequency of AMR genes and mutations conferring resistance to doxycycline, azithromycin, or ciprofloxacin has increased since 1990 (**Figure 4A**). This is explained largely by well described molecular events, including the acquisition of Integrative Conjugative Elements (ICEs) gained by 7PET in ∼1985-1992 during early wave 2^2,69^ (**Supplementary Figure 10**). Of note, the ICE in Geno7PET 3.1.2.1 sublineages (part of BD-2) carries a doxycycline resistance gene (*tet(59)*^38^) (**Figure 4**), as well as a ciprofloxacin resistance gene (*qnrVC1*^70,71^) (just in sublineages 3.1.2.1.0 and 3.1.2.1.1.0) and an azithromycin resistance gene (*mph(A)*^71^) (just in 3.1.2.1.0). As shown in **Supplementary Figure 11**, IncC plasmids^72^ carrying resistance genes to doxycycline (*tet(D)*, *tet(A)*), and/or azithromycin (*mph(A)*, *mph(E)*, *mrx*, *msr(E)*), and/or ciprofloxacin (*aac[6’]-Ib-cr*), have been gained by 7PET during waves 2 and 3, for example in China (in 2005)^73^, Zimbabwe (2018)^67^, and Yemen (2018)^23^. Chromosomally-encoded ciprofloxacin-resistance mutations in the *gyrA*/*parC* genes were relatively rare in wave 1 and 2 genomes but became almost entirely fixed in wave 3 7PET (**Supplementary Figure 12**). Since 2016, IncC plasmid-encoded azithromycin-resistance genes (e.g. *mph(A)*) have been common in AFR13/T13 (3.1.1.1) in the Middle East and Africa^23–25^, while ICE-encoded doxycycline-resistance genes (e.g. *tet(59)*) have been common in BD-2 (3.1.2) and restricted to Asia (**Figure 4B**; **Supplementary Figure 13**).

**Figure 4.**
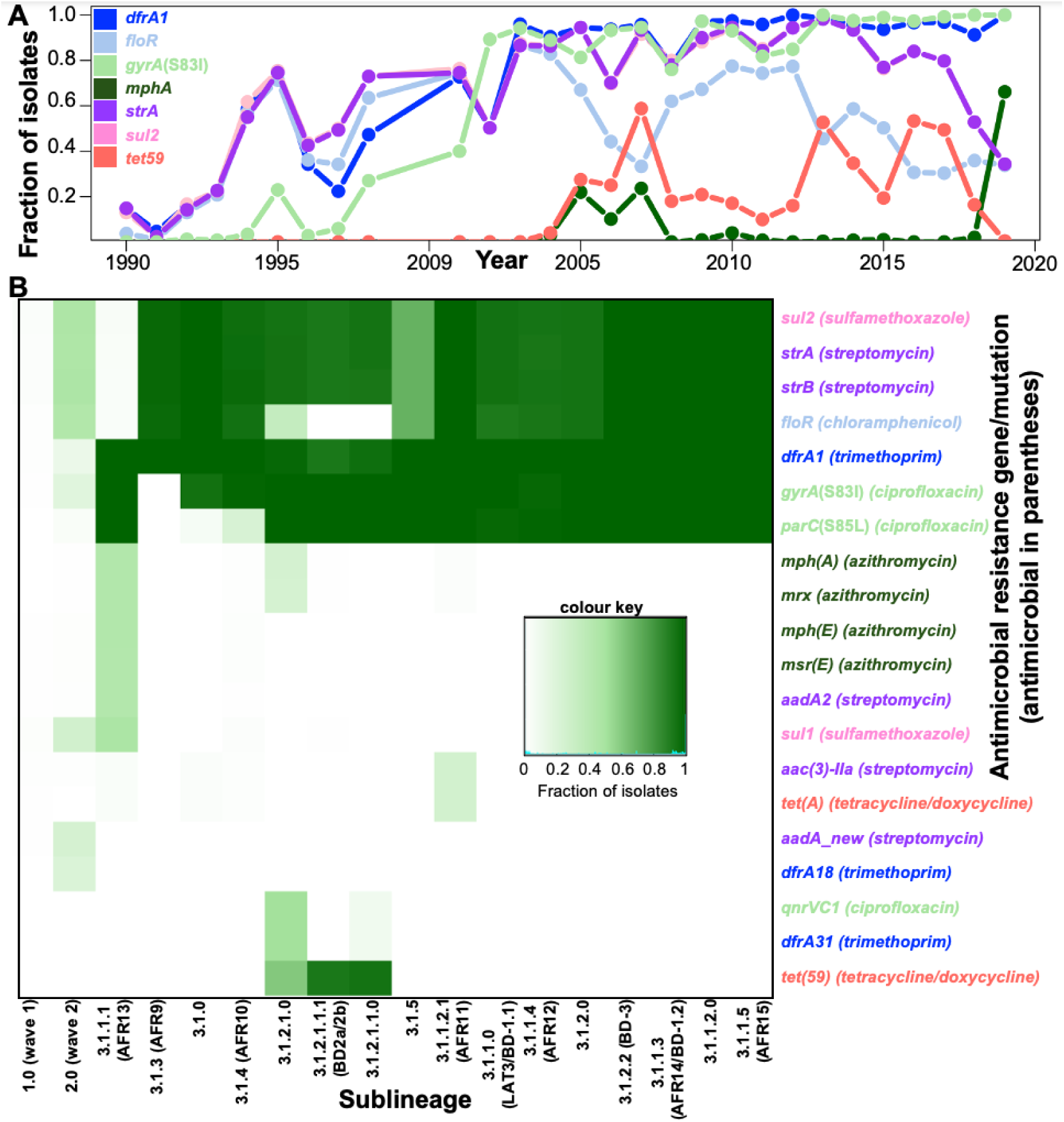
Frequency of key antimicrobial resistance genes/mutations in 7PET and its sublineages. **(A)** The fraction of 7PET isolates carrying key resistance genes and mutations to antimicrobial classes currently or previously used to treat vulnerable cholera patients^65,66^, as predicted using Pathogenwatch (see below). To avoid inaccurate estimates due to small sample sizes, the fraction was only estimated for years for which there were 50 or more isolates in our 6014-genome dataset. Note that in some cases the dataset includes multiple closely related isolates from the same outbreak (e.g. from Yemen 2016-2019^21,23^). **(B)** A heatmap showing the fraction of isolates of different 7PET sublineages carrying a wider range of resistance genes and mutations to those same antimicrobial classes.

### Genomic determinants of risk in non-epidemic cholera

*V. cholerae* has many deeply diverged lineages, but we find only two obvious clades on long branches in our phylogenetic tree of the species: ‘VcD’, a large clade of non-7PET lineages (including ELA-1, ELA-4 and MX-1) that is distantly related to 7PET^23^; and the ‘Phylocore Genome’ (PG) clade, which includes the epidemic 7PET and Classical lineages and closely related non-epidemic lineages^53^, some of which (e.g. Gulf Coast, Sudan, L3b, L9) are associated with small outbreaks^10–13,74,75^ (**Figure 2**; **Supplementary Figure 3**). Our 6014-genome dataset appears to span the full diversity of the PG and VcD clades, but not that of the species. That is, when we group *V. cholerae* lineages into broader ‘superclusters’ (see **Methods**), the number of PG and VcD superclusters collected reached a plateau by 2002 (**Supplementary Figure 14**). In contrast, the number of non-PG/VcD superclusters observed is still increasing rapidly over time, by ∼40-45 per decade (**Supplementary Figure 14**).

The most highly represented non-7PET lineages amongst our 6014-genome dataset include PG lineages, namely Gulf Coast-like^30^ (PopPUNK cluster VC2; part of L3b; 65 genomes), Classical (VC18; 34 genomes), MX-2^7^ (VC9; part of L3b; 22), ELA-3^7^ (VC25; part of L9; 17), Gulf Coast^7^ (VC13; 17), and VC21 (part of L3b; 15) – and VcD lineages, VC398 (17 genomes) and VC37 (11 genomes) – and a non-PG/VcD lineage, VC15 (16 genomes) (**Figure 1D**; **Supplementary Table 3A**). The bias towards PG and VcD lineages in our dataset likely reflects both bias towards storing and sequencing serogroup O1 (common in the PG clade; **Supplementary Figure 15**), as well as sequencing of isolates from outbreaks such as L3b outbreaks in China^10^ (**Supplementary Table 1A**). It may also reflect bias towards sequencing isolates from clinical cases (including both those from outbreaks and sporadic cases), since it appears that the PG and VcD clade lineages are associated with more clinical cases compared to other non-7PET lineages. That is, randomly selecting one isolate from each non-7PET PopPUNK cluster (in order to give equal weight to each lineage, regardless of its frequency in our dataset), the proportions of clinical/human isolates are higher for the PG clade (70.8% of cluster representatives; 17/24) and VcD clade (71.1%; 81/114), compared to all *V. cholerae* (46.9%; 218/465; Fisher’s tests: *P*=0.03, *P*=10^−5^; **Supplementary Figure 16**).

This higher rate of clinical cases may reflect greater pathogenic potential (e.g. due to acquisition of virulence factors) and/or greater opportunity to cause disease. Studies in human volunteers and animal models, principally involving 7PET and Classical lineage strains, show that virulence is primarily mediated by cholera toxin (Ctx), which causes acute watery diarrhoea, and toxin-coregulated pilus (TCP), essential for intestinal colonisation^17,18,76^. Additional virulence determinants include other toxins^77^, regulators^18^, and O-antigen genes^78^. While Ctx and TCP are the primary virulence determinants in the 7PET and Classical epidemic lineages, other virulence factors such as type III secretion systems (T3SSs) may be more important in non-epidemic lineages^79^. To support prediction of virulence genes in Pathogenwatch, and investigate their distribution across *V. cholerae* lineages (see below), we curated 28 virulence genes and 20 virulence-related gene clusters described in the literature^80–87^ (see **Methods**; **Supplementary Table 7A**, **B**). This library is used by the Vista tool (see **Methods**) in Pathogenwatch (https://pathogen.watch) to detect virulence genes and clusters.

We used this library to investigate virulence determinants in VcD. When we randomly selected one isolate from each PopPUNK cluster, while 71% of PG cluster representatives had the CTX prophage (which encodes Ctx) and 100% had the VPI-1 genomic island (which encodes TCP), these were very rare (0.1% and 0.0%) amongst VcD cluster representatives. However, VcD lineages were enriched for the *makA* toxin gene^88^ and the type 6 secretion system auxiliary cluster 1 (which encodes toxins *vgrG1*, *tseL*)^89^ (**Supplementary Table 7C**). We did not find any serogroup to be strongly associated with VcD clade isolates, which had 76 different serogroup phenotypes curated in our 6014-genome dataset. Although VcD clade lineages represent a relatively small proportion of *V. cholerae* diversity (5.5% of superclusters found in our dataset), they are approximately as common as non-VcD/PG lineages amongst travel isolates carried by humans, and amongst isolates from small outbreaks. That is, considering 330 non-7PET *V. cholerae* isolates from patients recently returned to the UK or Australia after international travel^90–92^, almost as many belonged to lineages in the VcD clade (44.2%; 146/330) as to non-VcD/PG clade lineages (45.5%; 150/330; **Supplementary Table 3G**). Similarly, when we searched the literature for reports of small outbreaks (excluding those caused by 7PET or its close relatives in the PG clade)^87,93–98^, three were caused by lineages in the VcD clade (one serogroup O144, one O47, one unknown), and four by non-VcD/PG lineages (two serogroup O5, one O75, one unknown; **Supplementary Table 3E**).

Non-7PET *V. cholerae* are often found in brackish water or saltwater in association with shellfish, and can also be found in freshwater^9,99,100^. However, relatively little is known about the ecological niches or geographies of specific non-7PET lineages or clades. In our dataset, non-PG/VcD lineages are found worldwide; for example, all isolates associated with an Austrian lake^100^ or collected from the environment in the USA^31,101^ belonged to non-PG/VcD lineages (**Figure 5**), as did many environmental isolates from Bangladesh^31^. In contrast, only 3 (1.6%) of 190 VcD clade isolates in our dataset were from Europe or the USA, but VcD lineages include nearly all environmental/clinical non-7PET isolates collected after the earthquake in Haiti 2010^102^, and during the war in Yemen 2018-2019^23^. This led us to hypothesise that VcD clade lineages are found in highly contaminated environments linked to human activity, such as sewage-contaminated environments. Consistent with this, 66.7% (4/6) of non-7PET sewage isolates in our dataset belong to the VcD clade, as do 71.4% (15/21) of sewage isolates published by Foster-Nyarko *et al* 2025^103^ (**Supplementary Table 3F**). Furthermore, in contrast to most non-7PET isolates, AMR mutations and genes are relatively common in VcD clade isolates (**Supplementary Figure 17**; **Supplementary Figure 18**), consistent with proximity to AMR gene reservoirs in sewage and/or other human/agricultural waste. The relatively high frequency of VcD clade isolates amongst travel-associated isolates, clinical cases, and small outbreaks (see above) is also consistent with the hypothesis that the VcD clade is associated with highly contaminated environments linked to human activity, such as sewage-contaminated environments, increasing its opportunities for carriage and disease in regions with poor water/sanitation infrastructure.

**Figure 5.**
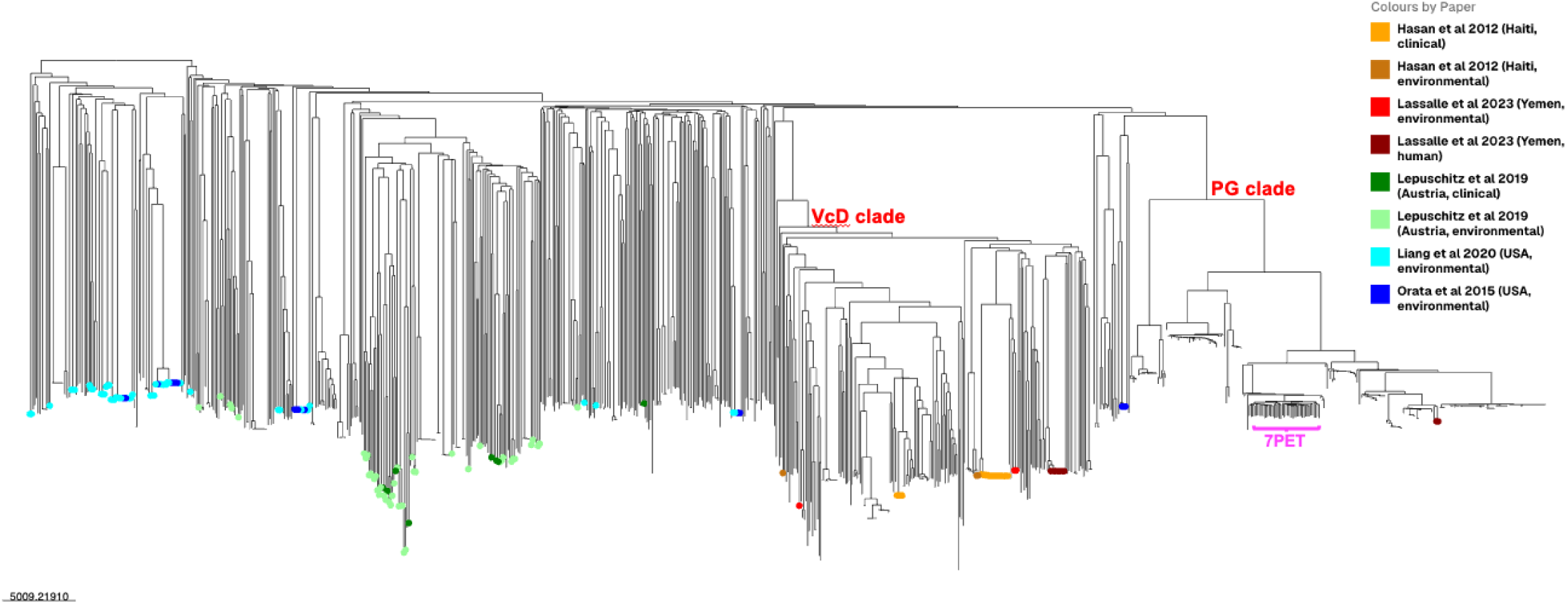
A phylogenetic tree of all *V. cholerae* isolates in our 6014-genome dataset that do not belong to the VC1 PopPUNK cluster (which corresponds to 7PET), highlighting isolates collected from the USA, Austria, Haiti, and Yemen, published in five papers. The tree includes all 1026 *V. cholerae* isolates in our 6014-genome dataset that do not belong to PopPUNK cluster 1 (which corresponds to 7PET). The clade of 43 isolates labelled ‘7PET’ are 7PET genomes sequenced using early ONT technology from Ekeng *et al* 2021^104^, which PopPUNK did not assign to the 7PET PopPUNK cluster VC1 because they had a high rate of sequencing errors. The tree was produced using Pathogenwatch^47^ and plotted using Microreact^105^. The nodes are coloured by the country and source (environmental or clinical) of the isolates, for isolates from five papers, on Haiti (*n*=25)^102^, Yemen (*n*=15)^23^, a lake in Austria (*n*=54)^100^, and environmental isolates from the USA (*n*=72)^31,101^. Two large named *V. cholerae* clades, the PG clade^53^ and the VcD clade^23^ are labelled. The tree was rooted using the *Vibrio paracholerae* and *Vibrio tarriae* isolates as the outgroups. *V. paracholerae* and *V. tarriae* genomes were identified using our PopPUNK database for superclusters (see **Methods**). The scale-bar shows the number of SNPs (single nucleotide polymorphisms) between isolates in their core genome sequences, calculated by Pathogenwatch.

## Discussion

Genomics now plays a critical role in tracking and managing major infectious diseases, including influenza, COVID-19, typhoid fever, and pneumococcal disease, with standardised nomenclature and easy-to-use bioinformatics tools helping to translate genomic insights into public health benefits^106–109^. Maximising use of genomics is essential for developing rational control measures that aim to prevent cholera outbreaks rather than dealing with their consequences. However, for over a century, cholera public health and research have been hampered by confusion and dissent over definitions and nomenclature for cholera, ‘cholera-like’ diseases, and their causative lineages of *V. cholerae* and closely related species^110^. In the last 15 years, genome data has revealed the nature and relevance of the epidemic 7PET lineage and provides the highest resolution for describing its substructure^2^, but consistent nomenclature and easy-to-use tools are needed for cholera genomics to have real-world health impact.

We present new *Vibrio cholerae* species-wide and 7PET-specific classification schemes and tools based on WGS data (**Figure 2**, **Figure 3**), delivered through the Pathogenwatch platform^44–47^ (https://pathogen.watch), providing easy-to-use and community-relevant analytics for academic research and public health. Our PopPUNK database allows rapid identification of isolates belonging to the high-risk ‘epidemic lineage’ (7PET) highlighted by the WHO GTFCC^5^. Accurate sublineage classification through Geno7PET will support precise reporting and tracking of 7PET outbreaks globally, helping identify differences between sublineages in geographic spread and potentially other epidemiological characteristics such as symptoms. The Pathogenwatch platform and 6014-genome dataset will also support close monitoring of AMR. In addition, they can be used to create ‘genetic report cards’ to highlight disease and AMR risks to policymakers, either via Pathogenwatch’s genome reports and ‘collections’^44–47^; or via VibReport, which generates *V. cholerae*-specific reports aimed at policymakers, rooted in GTFCC definitions for cholera control and based upon Pathogenwatch’s output analytics^111^.

We plan to create a community of practice around the Geno7PET and PopPUNK schemes to allow new lineages and sublineages to be incorporated as they are discovered or emerge, while adding genomes and metadata (**Supplementary Table 1F**) to the curated dataset. The 6014-genome dataset is biased towards 7PET and other *V. cholerae* lineages causing clinical cases. Our analysis suggests huge undiscovered diversity outside the PG and VcD clades, highlighting the need to sequence isolates from more diverse geographic regions and environmental niches to gain a complete picture of *V. cholerae* diversity, and to move towards prediction of new risks rather than recognising them in retrospect. This will enable us to distinguish between the emergence of new, high-risk lineages with the potential for global dissemination (e.g. 7PET in the 1960s), and lineages that pose a substantial local risk but have limited potential for global spread (e.g. serogroup O139 in the 1990s and 2000s^15^, and the VcD clade lineages, which appear to be associated with human contamination of the environment). The aim is to maximise the impact of scarce cholera control resources, by embedding genomics into surveillance, and translating emerging risks into actionable insights for policymakers.

## Methods

### Global dataset of V. cholerae genomes and metadata

We gathered 6127 published genomes from publications published prior to October 2023, and two unpublished genomes that are commonly included in analyses (**Supplementary Table 1A**; **Supplementary Methods**). Metadata was curated from the papers, and included isolate name and alternative names, date and country of collection, source (e.g. environmental, clinical, etc.), and laboratory phenotype data such as serotype, serogroup, biotype, and antimicrobial susceptibility testing (AST) results (recorded using the abbreviations in **Supplementary Table 8**). If necessary, we converted raw AST results to susceptible/intermediate/resistant phenotypes using the *V. cholerae* breakpoints in the Clinical and Laboratory Standards Institute guidelines^112^.

Genome assemblies were retrieved from GenBank^113^, RefSeq^114^, or the European Nucleotide Archive (ENA)^115^; or if there was no available assembly we assembled short reads using SPAdes^116^, Velvet^117^ or Unicycler^118^, and long reads using Dragonflye^119^ (**Supplementary Methods**).

To ensure only high-quality assemblies were included, we discarded 95 genomes that had >700 contigs; or a GC content below the smallest GC content (41.27%) or above the largest GC (48.56%) of the *V. cholerae* genomes in RefSeq^114^; or a total length that was <10% smaller than the smallest *V. cholerae* genome in RefSeq or >10% larger than the largest (i.e., <3,279,754 bp or >5,307,202 bp; **Supplementary Methods**). We also discarded 20 assemblies that were not classified as *V. cholerae* by the Speciator tool (Yeats, C. *et al* 2026, manuscript in preparation) in Pathogenwatch (**Supplementary Table 1D**). After these steps, 6014 genomes remained.

We created 60 Pathogenwatch ‘collections’ (see below) containing subsets of the 6014 genomes, by creating a collection for each paper that published ≥10 *V. cholerae* genomes (**Supplementary Table 1A**).

### Curation of novel MLST alleles and sequence types

The 6014 genomes were assigned to multi-locus sequence types (MLST) in the Octavia *et al* 2013^29^ scheme by using Pathogenwatch (see below). We manually curated 38 novel MLST alleles, and 22 novel MLST sequence types containing novel alleles, each supported by at least two genomes belonging to the same PopPUNK cluster, and submitted these to the PubMLST database^120^ (**Supplementary Table 3B**). We also curated 15 novel MLST sequence types containing a novel combination of previously known alleles, each supported by at least one genome, and submitted these to PubMLST (**Supplementary Table 3B**).

PopPUNK database for V. cholerae lineages.

Using PopPUNK version 2.6.0^49^, we identified appropriate clustering model parameters for *V. cholerae* by analysing a dataset of 148 diverse *V. cholerae* genomes from Domman *et al* 2017^7^. We found that using kmer sizes of 15-35 bp and a core distance threshold of 0.001 (disregarding accessory distances) resulted in 60 PopPUNK clusters that agreed with previously named lineages such as 7PET, MX-2, and Classical (**Supplementary Methods**). Given the significance of 7PET to public health, we used this PopPUNK database to classify an independent dataset of 177 isolates’ genomes, confirming that it had correctly distinguished 7PET from non-7PET isolates (**Supplementary Table 9**).

We next built a more comprehensive PopPUNK database in order to identify and classify additional lineages represented among the 6014 high-quality published genomes (see above), as well as among unpublished (and recently published) *V. cholerae* genomes from GenBank^113^ (6533 genomes), the ENA^115^ (5491 genomes), PubMLST^120^ (1844 genomes), and 5490 *V. cholerae* genomes from a dataset of 661,405 bacterial genomes previously assembled from ENA sequence reads^121^ (**Supplementary Methods**). We filtered these assemblies using the same quality criteria as used for our dataset of high-quality published 6014 genomes (see above). The total dataset comprised 25,372 *V. cholerae* genomes, and when the same core distance threshold of 0.001 was used as in the initial database, our final PopPUNK database subdivided these genomes into 1869 clusters.

### Diversity within PopPUNK clusters

The number of SNPs (single nucleotide polymorphisms) between isolates of each PopPUNK cluster was estimated by building a ‘collection’ for each cluster using the Pathogenwatch online platform (see below) and downloading its count of genetic differences between each pair of isolates in their 2736 *V. cholerae* core genome sequences (see below; **Supplementary Methods**).

For 7PET isolates collected between 2013 and 2023, to avoid including many isolates from one outbreak in the estimate of diversity, we took one isolate for each country+year combination (giving a median pairwise estimate of 81 core genome SNPs).

PopPUNK database for identifying large V. cholerae clades and closely related species.

We also created a PopPUNK database using a higher core distance threshold of 0.0106, which identified 614 ‘superclusters’. Several superclusters were found to correspond to the recently recognised species *V. paracholerae* and *V. tarriae*^50,51^, as well as large *V. cholerae* clades such as the ‘VcD’ clade^23^ and the ‘Phylocore Genome’ (PG) clade^53^ (**Supplementary Methods**; **Supplementary Table 2B**, **C**). Using this PopPUNK database of superclusters, we classified nine of our 6014 genomes as *V. tarriae* and 99 as *V. paracholerae*; these were used to train the Speciator tool (Yeats C. *et al* 2026, manuscript in preparation) in Pathogenwatch so that it can now identify *V. tarriae* and *V. paracholerae*.

### Geno7PET classification scheme for 7PET sublineages

We used snippy v4.6.0 (Torsten Seemann, https://github.com/tseemann/snippy) to find SNPs relative to the N16961 reference genome^62^ in a training set of 2598 genomes, comprising 2572 sequenced 7PET isolates (a subset of our 6014 published genomes) for which Taylor-Brown *et al* 2023^38^ curated sublineage information, as well as assemblies for the recently emerged AFR14/T14 (20 isolates)^40^ and AFR15/T15 sublineages (6 isolates)^42^ (**Supplementary Methods**; **Supplementary Table 4A**). A total of 20,420 distinct SNP sites were found in the 2598 isolates.

We investigated whether we could find discriminatory SNPs that are strongly associated with potential 7PET sublineages/clades, including: the three ‘waves’ of 7PET^2^; clusters and subclusters of 7PET genomes identified using Bayesian Analysis of Population Structure (BAPS) by Taylor-Brown *et al* 2023^38^; and 7PET sublineages named in the literature (e.g. AFR11/T11, etc.)^21,35,38,40–42^. For each SNP site we calculated the Weir and Cockerham estimate of the site-by-site *F_ST_* for each potential 7PET sublineage/clade using the hierfstat R package version 0.5-11^122^ (**Supplementary Methods**). The *F_ST_* (fixation index) value for a particular SNP site indicates whether allele frequencies at the SNP site are the same in a particular 7PET sublineage as in all other 7PET isolates (*F_ST_* = 0.0), or whether there is complete differentiation between that 7PET sublineage and other 7PET isolates (*F_ST_* = 1.0; e.g. A in all members of the sublineage, but G in all other 7PET isolates). Using this approach, we identified 307 discriminatory SNPs positioned at key nodes in the 7PET phylogeny (**Figure 3**; **Supplementary Table 4B**). Sublineages with SNPs having high *F_ST_* values (≥0.95; **Supplementary Table 4B**) were placed in a taxonomy (**Figure 3**) consistent with published phylogenetic trees^2,21,35,38,40,42,61^ and our own phylogenetic tree based on our curated Vibriowatch dataset genomes (**Supplementary Figure 7**).

Some BAPS subclusters described by Taylor-Brown *et al*^38^ were polyphyletic or paraphyletic with respect to Taylor-Brown *et al*^38^’s whole genome phylogeny for 7PET, and we were unable to identify discriminatory SNPs for them. These groups were still included in Geno7PET, but assigned labels ending in ‘.0’, following the approach used in the GenoTyphi scheme for *S.* Typhi^58^. In other words, classes in our taxonomy with names ending in ‘.0’ are intended to capture such isolates that clearly belong to the parent class but lack the discriminatory SNPs for any of that parent’s child classes (**Figure 3**; **Supplementary Figure 8**; **Supplementary Methods**).

### Algorithm for classifying 7PET assemblies to Geno7PET classes

We developed an algorithm to use the set of 307 discriminatory SNP sites to genotype a 7PET genome assembly, that is, by placing it in our hierarchy of sublineages (**Figure 3**). The algorithm has the following steps (**Supplementary Figure 5**; https://github.com/avrilcoghlan/geno7PET/; **Supplementary Methods**): (A) To check which discriminatory SNPs are present in the assembly, we use BLASTN^123^ with a word size of 20 bp, to search for the sublineage-specific allele at each SNP site (the base found at the discriminatory SNP site in the sublineage with which it is associated, plus the 50 bp upstream and downstream of the SNP site in the N16961 reference genome). A clade/sublineage-specific allele is considered present in the assembly if it has a BLASTN match with 100% identity in the assembly. (B) We carry out an initial classification of the assembly, by assigning to it any sublineages/clades (Geno7PET classes) for which we found ≥50% of the sublineage’s (class’s) discriminatory SNPs in the assembly. The relatively relaxed threshold of 50% was used to allow for isolates that diverged very early in a sublineage’s evolution, which may lack some of the sublineage’s discriminatory SNPs; and for isolates with low-quality sequencing data or assemblies, in which some discriminatory SNP sites may be masked by sequencing errors or missing from the assembly. (C) We traverse the tree from the root downwards in a breadth-first search, pruning any class assignments that do not lie on a single path from the root to the most precise assignment (i.e. the assigned class that is furthest from the root in terms of number of edges), as we assume assignments that do not lie on that path are likely due to homoplasy or sequencing errors (**Supplementary Methods**). If the initial classification set for an assembly includes two or more classifications at the same level of the hierarchy (e.g. 3.1.1 and 3.1.2), the SNP data for that assembly is considered inconsistent (which can occur if the assembly contains a mixture of sublineages) and the assembly is judged unclassifiable (**Supplementary Figure 6**; **Supplementary Methods**). (D) We traverse the tree again, this time from the most-precise-node upwards to the root, checking that there is exactly one class assigned along the most-precise-node-to-root path at each level of the hierarchy. (E) The final classification for the assembly is taken to be its most precise assignment. (F) If this most precise assignment is an internal node in the hierarchy (e.g. 3.1.1), the assembly is assigned to a child class ending in ‘.0’ (e.g. 3.1.1.0), designed to capture isolates that cannot be confidently placed in any of that internal node’s (e.g. 3.1.1’s) other child classes (e.g. 3.1.1.1, 3.1.1.2, etc.; **Figure 3**; **Supplementary Figure 8**).

### Assessing Geno7PET’s accuracy

The accuracy of Geno7PET was first estimated based on 1978 genomes in the training set (**Supplementary Table 4A**) that were classified by Geno7PET (**Supplementary Table 5A**). Discrepancies between the Geno7PET class and the curated 7PET sublineage in the training data (**Supplementary Table 4A**) were investigated by using Pathogenwatch (see below) to build a phylogenetic tree of the isolates in the training data that were curated as belonging to that particular 7PET sublineage, as well as 17 representatives of diverse Geno7PET classes (**Supplementary Table 5D**). All discrepancies between Geno7PET classifications and curated sublineages in the training dataset were found based on phylogenetic analyses to be due to errors in the curated sublineages in the training set (e.g. **Supplementary Figure 19**; **Supplementary Table 5A**). Accuracy was also estimated based on an independent test set of 1511 isolates (**Supplementary Table 5B**, **C**).

### Including Vibrio cholerae in the Pathogenwatch platform

Pathogenwatch (https://pathogen.watch) is a web application used widely for analysis of pathogen genomic data^44–47^. Pathogenwatch ingests and performs quality control on all publicly available genomes from the ENA, and for supported species has a library of core genome sequences, and analytics driven by community needs and community best practice. Users can have a single genome report returned with all relevant analytic results, cluster multiple genomes together, and explore genome-to-genome relationships and results across time and location (within a ‘collection;) (see below; **Supplementary Methods**). A set of 2736 core genome sequences for *V. cholerae* were identified based on 15 published 7PET genomes representing different sublineages of 7PET^2,21,35^ and two published genomes belonging to other non-7PET lineages, chosen based on the quality and completeness of their assemblies (**Supplementary Table 10**; **Supplementary Methods**). The 17 genomes, as well as our dataset of 6014 curated *V. cholerae* genomes and associated metadata, were publicly released in Pathogenwatch.

Users can upload *V. cholerae* reads to be assembled or *V. cholerae* assemblies to Pathogenwatch (https://pathogen.watch/), for typing using MLST (using the *V. cholerae* scheme by Octavia *et al* 2013^29^), PopPUNK^49^ (using our database; see above), and Geno7PET (for genomes that belong to PopPUNK cluster VC1, i.e. 7PET). Plasmid replicon marker sequences are detected in genomes using Pathogenwatch’s IncTyper tool, which uses the PlasmidFinder database for *Enterobacteriaceae*^124^ (in the absence of one for *Vibrionaceae*). User and/or public genomes can be clustered by Pathogenwatch based on single-linkage clustering of core genome MLST (cgMLST) allele differences, using the *V. cholerae* cgMLST scheme of Liang *et al* 2020^31^. To allow deeper investigation of genomes’ relationships, the cgMLST clusters, or other user-selected genomes, can be used to create Pathogenwatch ‘collections’ which include SNP-based neighbour-joining trees based on the 2376 *V. cholerae* core genome regions (see above). Pathogenwatch v96 was used for analyses described in this paper.

### Predicting AMR genes/mutations and AMR phenotypes

We curated a set of AMR genes and mutations (alleles) that are described in the literature as present in *V. cholerae*^23,35,67,125–128^, or which we predicted in a *V. cholerae* isolate’s genome using abricate version 1.0.1 (Seemann T., https://github.com/tseemann/abricate) using the NCBI AMRFinderPlus database^129^ (**Supplementary Table 6A**; **Supplementary Methods**; https://github.com/pathogenwatch-oss/amr-libraries/blob/main/666.toml). We focussed in particular on AMR genes and mutations found in 7PET, and on the antimicrobial classes that include the WHO-recommended treatments for the most vulnerable cholera patients (doxycycline, azithromycin, and ciprofloxacin^65^). We did not include AMR genes that are found in the standard laboratory strain N16961 of *V. cholerae* (e.g. MATE family multidrug efflux pumps), which was collected early in the 7^th^ pandemic in 1975 and is sensitive to antimicrobials, as we assume that they contribute little to AMR phenotypes. To name *V. cholerae* AMR genes and mutations in our curated set, we used the nomenclature used in the *V. cholerae* literature and/or by Roberts *et al* 2012^130^ and/or in the CARD database^131^.

Our curated set of AMR genes and mutations was added to Pathogenwatch’s AMRSearch tool (https://github.com/pathogenwatch-oss/amr-search), which can use it to predict AMR genes and mutations in *V. cholerae* genomes, either within Pathogenwatch (https://pathogen.watch) or as a standalone tool. AMRSearch identifies BLASTN^132^ matches of ≥90% identity and ≥98% coverage to genes/alleles in our manually curated set. AMRSearch also searches *V. cholerae* assemblies for AMR genes and mutations from Pathogenwatch’s libraries of Gram negative ESBLs and carbapenemases (https://github.com/pathogenwatch-oss/amr-libraries/).

AMRSearch also predicts AMR phenotypes, using genotype-to-phenotype prediction rules that we developed for *V. cholerae* (**Supplementary Table 6B**). Based on the presence of AMR genes and variants in an isolate’s genome, AMRSearch predicts the AMR phenotype for each antimicrobial as ‘resistant’, ‘intermediate’ or ‘none’, using information that we curated from the literature on the relationships between AMR genotypes and phenotypes in *V. cholerae*, or in a few cases using information from the CARD database^131^ for other bacteria where species-specific information for *V. cholerae* was not available (see evidence listed in **Supplementary Table 6B**).

AMRSearch v3.1.2 with the *V. cholerae* AMR library v0.0.23 were used for analyses of AMR.

### Assessing AMRSearch’s accuracy in predicting AMR phenotypes

When assessing AMRSearch’s prediction sensitivity for AMR phenotypes, we considered 7PET isolates in our Vibriowatch dataset that had curated antimicrobial susceptibility test (AST) phenotypes. For this purpose, we excluded doxycycline resistance phenotypes from Lassalle *et al* 2023^23^ that could not be replicated.

### Predicting virulence genes and clusters

We developed the ‘Vista’ tool to predict the presence of a set of key *V. cholerae* virulence genes and virulence-related gene clusters (**Supplementary Table 7A, B**). A virulence gene was included if it is widely described in the literature as a *V. cholerae* virulence gene based on experimental studies and/or genomic analyses^80–87^. Virulence gene clusters were included if they contained at least one such gene. The gene sequences for the *V. cholerae* virulence genes were either taken from KEGG^133^, Biocyc^134^, or GenBank^113^, as specified in **Supplementary Table 7A, B**.

Vista predicts that a *V. cholerae* assembly contains a virulence gene if it has a BLASTN^132^ match with *E*-value ≤1e-20 to the DNA sequence of the virulence gene from the N16961 reference strain^62^ (or other strain specified in **Supplementary Table 7A, B**), and the BLAST match region lacks any frameshifts or premature stop codons. Vista reports the virulence gene as ‘present’ if the BLAST match covers ≥80% of the reference gene sequence specified in **Supplementary Table 7A, B**, and ‘partially present’ otherwise. Our virulence gene library and virulence prediction code (‘Vista’) are available at https://github.com/pathogenwatch-oss/vista, and can be run either within Pathogenwatch or as a standalone tool. Vista v4.0.0 was used for analyses of virulence.

### Predicting serogroup

Our Vista tool also predicts serogroups of *V. cholerae* isolates, which are determined by its O-antigen biosynthetic gene cluster, a multi-gene locus^19^. An isolate is predicted to have serogroup O1 if its genome contains a BLASTN^132^ match with *E*-value ≤1e-20 to the *rfbV* gene^135^ from the N16961 reference strain^62^. Similarly, an isolate is predicted to have serogroup O139 if its genome contains a BLASTN match with *E*-value ≤1e-20 to the *wbfZ* gene^136,137^ from strain MO10. The BLAST match regions must lack any frameshifts or premature stop codons. If Vista does not predict an isolate to have either serogroup O1 or O139, it reports its predicted serogroup as ‘non-O1/O139’.

### Visualisations

Plots were created using R packages ggplot2 v. 3.5.1, sf v. 1.0.22, rnaturalearth v. 1.1.0, and rnaturalearthdata v. 1.0.0.

### Use of AI in writing the manuscript

At the final stages of writing the manuscript, AI (ChatGPT Plus with the GPT-5.6 Sol model) was used to identify some potential places where the text could be shortened without losing meaning.

## Acknowledgements

We thank Josefina Campos, Sol Haim, Rebecca Stout, Charlie Luchen, Harriet Ng’ombe, Angelika Kritz-Wilson, Silvia Argimón, and François-Xavier Weill for advice and feedback regarding the Vibriowatch project; John Lees for advice on PopPUNK; Jennifer Ritchie for discussion about *V. cholerae* virulence genes; Michelle Dziejman for T3SS gene sequences; and Sophie Octavia for advice on MLST. We are grateful to participants on the Vibriowatch and Cholera Genomics Courses run in Zambia, Malaysia and Morocco for very helpful discussions. We thank the Wellcome Sanger Institute (WSI) Parasites and Microbes (PAM) Programme Core team and the WSI PAM Informatics team for invaluable technical support and advice. We are grateful to members of the Thomson team and the Sanger PAM Programme for helpful discussions, especially Stephen Bentley.

This work was supported by the Gates Foundation [INV-003729, INV-064423], the Wellcome Trust [220540/Z/20/A], and a Wellcome Trust Janet Thornton Fellowship, and the Sanger Translation Fund. A.C. was supported by INV-003729 and INV-064423; M.J.D., A.B., M.A.B., S.S., L.B., A.Caz., S.D., F.L., M.M., S.M., N.S., A.T.-B., S.L. and N.R.T. by 220540/Z/20/; J.M. by INV-064423 and 220540/Z/20/; A.L.B. by a Wellcome Trust Janet Thornton Fellowship; V.S. by 220540/Z/20/ and the Sanger Translation Fund; and E.N. by INV-064423. The development of Pathogenwatch is supported by The Centre for Genomic Pathogen Surveillance and the UK National Institute for Health and Care Research award NIHR133307 to D.M.A. and C.Y.

The conclusions and opinions expressed in this work are those of the authors alone and shall not be attributed to the Gates Foundation or the Wellcome Trust or NIHR. The funders had no role in study design, data collection and analysis, decision to publish or preparation of the manuscript. Under the grant conditions of the Foundation, a Creative Commons Attribution 4.0 License has already been assigned to the Author Accepted Manuscript version that might arise from this submission. Please note works submitted as a preprint have not undergone a peer review process.

## Author contributions

A.C., M.J.D., N.R.T., C.Y., D.M.A., S.S., F.L., A.L.B., A.T.-B. and A.Caz. conceived and designed the *V. cholerae* component of Pathogenwatch. D.M.A. conceived the Pathogenwatch application. C.Y. and D.M.A. developed the Pathogenwatch application. A.C. and S.S. curated genomic data and metadata, and AMR and virulence genes for *V. cholerae.* S.D. and F.L. generated assemblies. A.C., F.L., M.J.D., N.R.T., M.A.B., L.B., S.L., S.M. and N.S. contributed to the conception, design and interpretation of the PopPUNK database. A.C., M.M., M.A.B., L.B., V.S., A.B. and N.S. contributed to the conception, design and interpretation of Geno7PET. A.C. developed and tested the PopPUNK database for *V. cholerae* and Geno7PET. A.C. analysed the data. C.Y. incorporated the genomic data and metadata, AMR and virulence genes, PopPUNK database, and Geno7PET into Pathogenwatch. A.C., A.L.B, M.J.D., E.N., J.M., L.B., and N.S. and N.R.T. contributed to teaching material related to the Vibriowatch project. A.C. drafted the manuscript, and M.J.D., M.A.B. and N.R.T. contributed substantial revisions. All authors contributed to revisions of the manuscript and approved the final version. A.C., M.J.D., D.M.A. and N.R.T. obtained funding. N.R.T. and D.M.A. oversaw the project.

