## Supplementary Figures for "A genomic surveillance platform and high-precision typing schemes for *Vibrio cholerae* and its pandemic lineage"

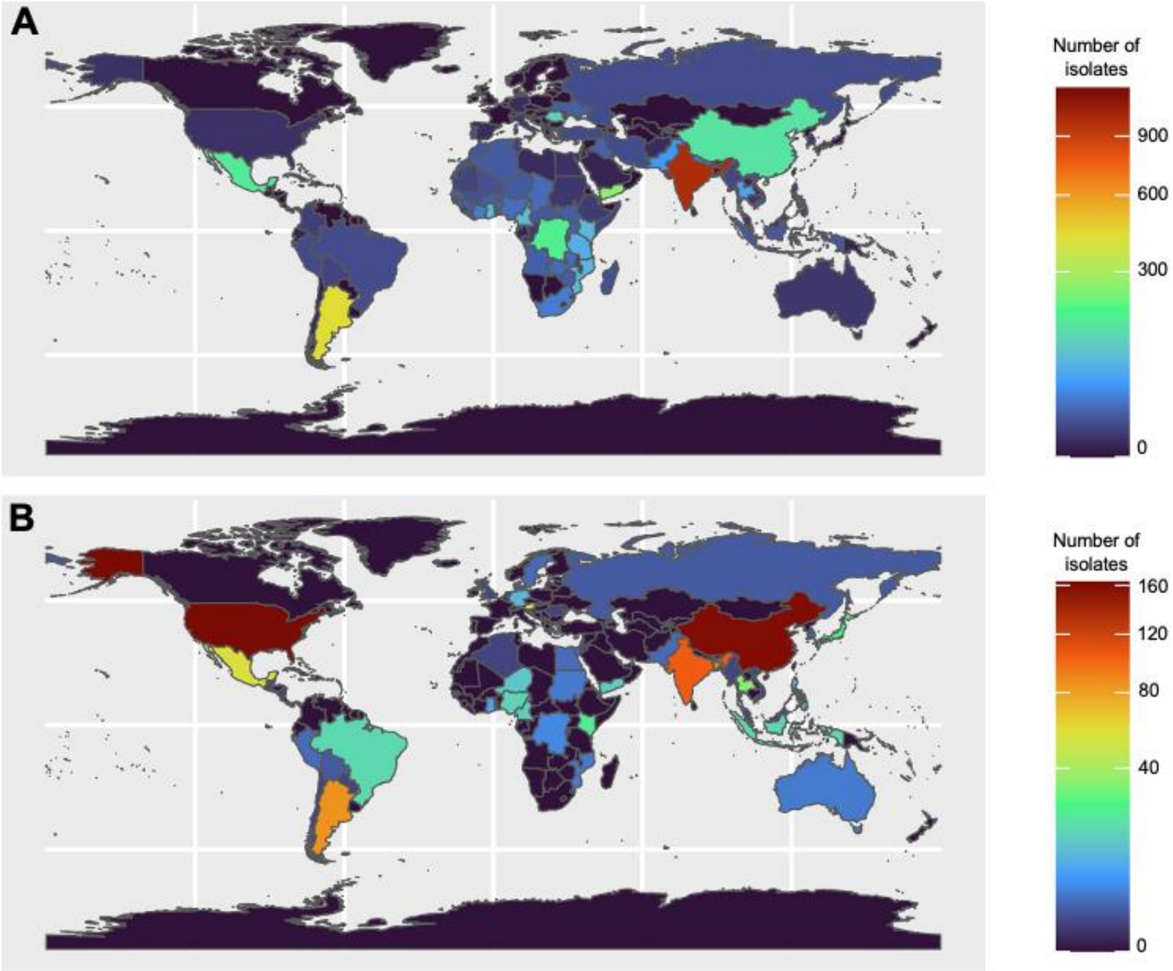


**Supplementary Figure 1.** Geographical sources of the 6014 curated genomes, subdivided into the **(A)** 4988 7PET isolates, and **(B)** 1026 non-7PET isolates. This figure was created using R packages ggplot2 v. 3.5.1, sf v. 1.0.22, rnaturalearth v. 1.1.0, and rnaturalearthdata v. 1.0.0.

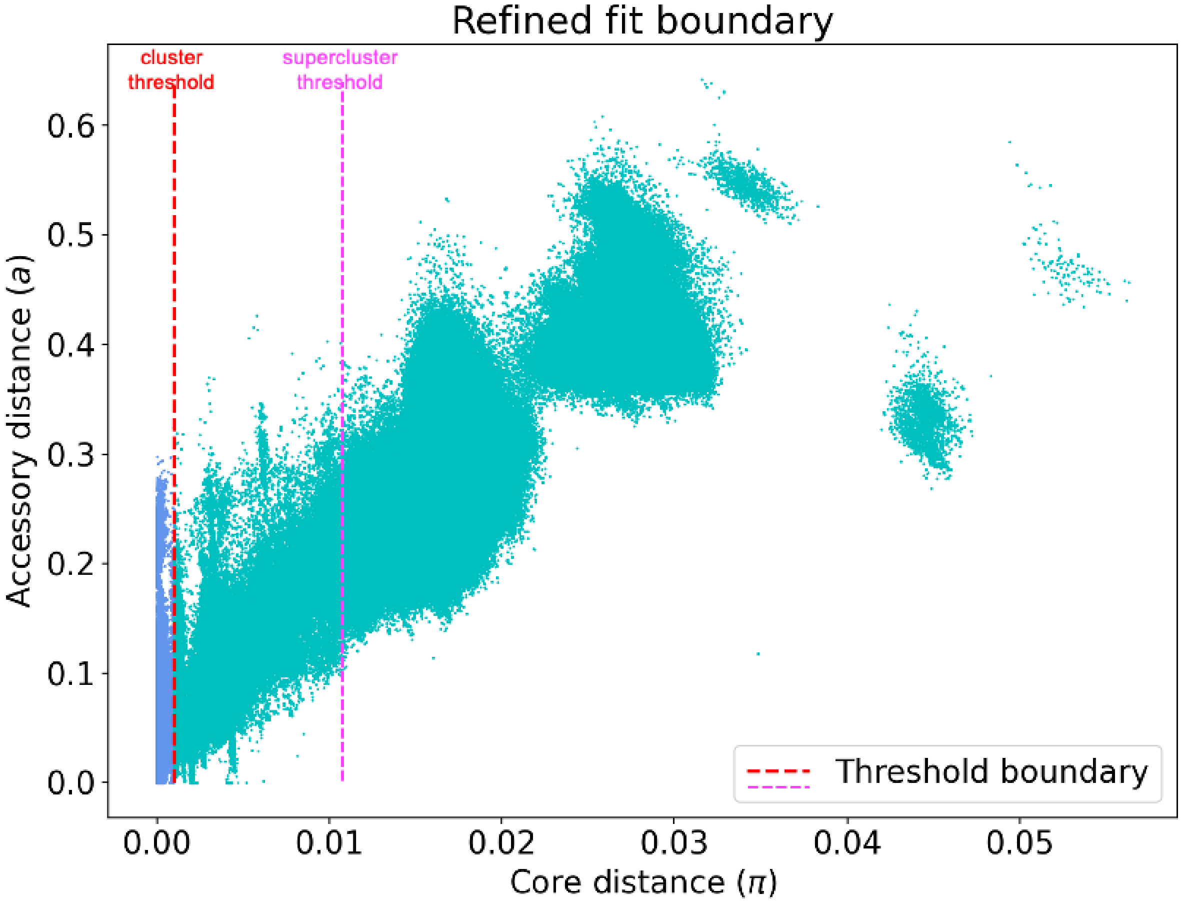


**Supplementary Figure 2.** PopPUNK was used to estimate pairwise core and accessory distances for the large set of diverse *V. cholerae* genomes used to build our final PopPUNK databases (see **Methods** for details). The core and accessory distances were calculated based on shared DNA kmers with lengths between 15 and 35 bp. The decision boundary used to define PopPUNK clusters (corresponding to lineages) was set at a core distance of 0.001 (red dashed line). The decision boundary used to define PopPUNK ‘superclusters’ (used for distinguishing *V. cholerae* from *V. paracholerae/V. tarriae* and identifying large clades within *V. cholerae*) was set at a core distance of 0.0106 (pink dashed line). Note that accessory distances were not used to define PopPUNK clusters or superclusters, as they varied greatly within previously named *V. cholerae* lineages (e.g. within 7PET or within MX-2), and so did not help to distinguish closely related *V. cholerae* lineages (e.g. 7PET versus MX-2).

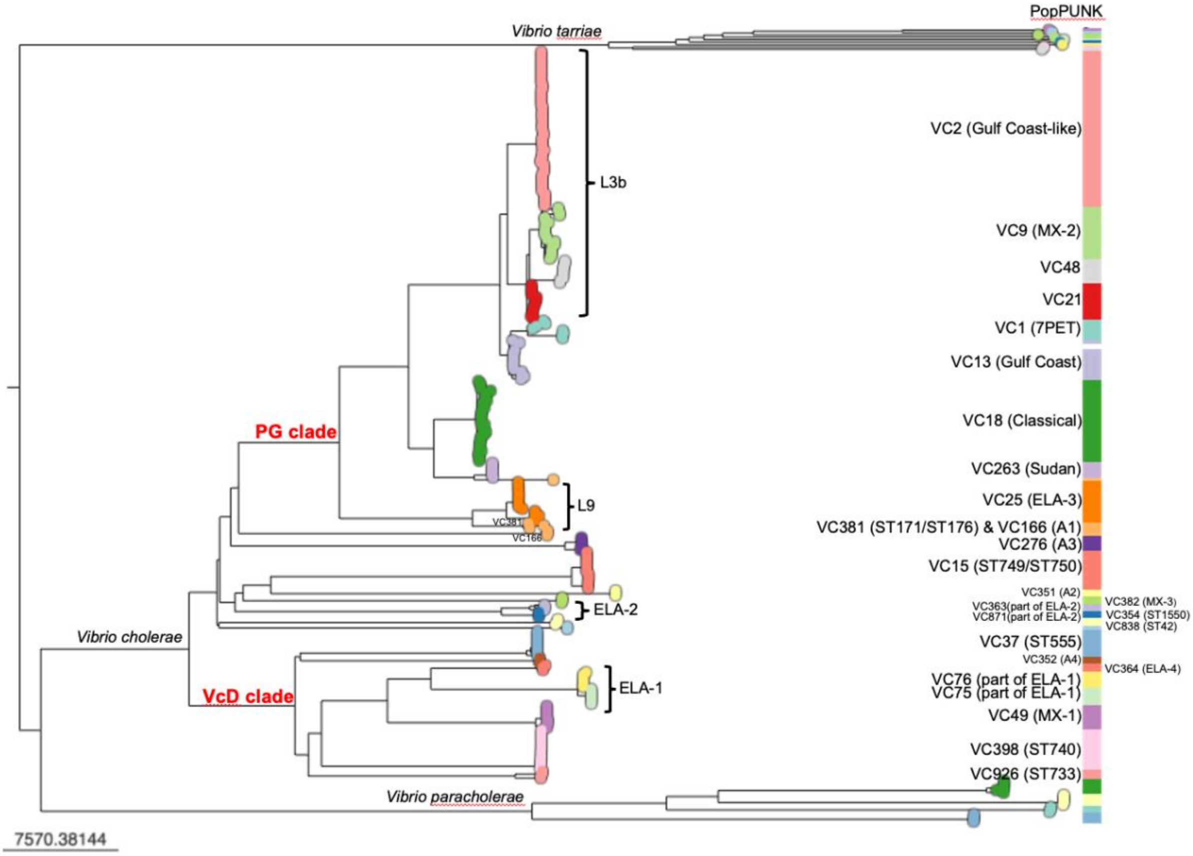


**Supplementary Figure 3. A phylogenetic tree of isolates belonging to known *Vibrio cholerae* lineages.** The tree was produced using Pathogenwatch[47], and plotted using Microreact[105], and includes 330 *V. cholerae* isolates, which belong to the ten most frequent lineages (PopPUNK clusters) in our curated dataset of 6014 genomes, to lineages collected on multiple continents, and to other named lineages described in the literature. Lineages are labelled using PopPUNK clusters, and also historical nomenclature[7,10,13,30,50,138], or by MLST sequence type in the Octavia *et al* 2013 scheme[29]. The broader L3b and L9 lineages, which have caused small clusters of cases or geographically restricted outbreaks[10,11,12,30], and recently recognised species *V. paracholerae* and *V. tarriae*[50,51] are indicated. *V. paracholerae* and *V. tarriae* genomes were identified using our PopPUNK database of superclusters (see **Methods**). Two large named *V. cholerae* clades, the PG clade[53] and the VcD clade[23] are also labelled. The tree was rooted using *V. tarriae* as the outgroup. The scale-bar shows the number of SNPs (single nucleotide polymorphisms) between isolates in their core genome sequences, as calculated by Pathogenwatch.

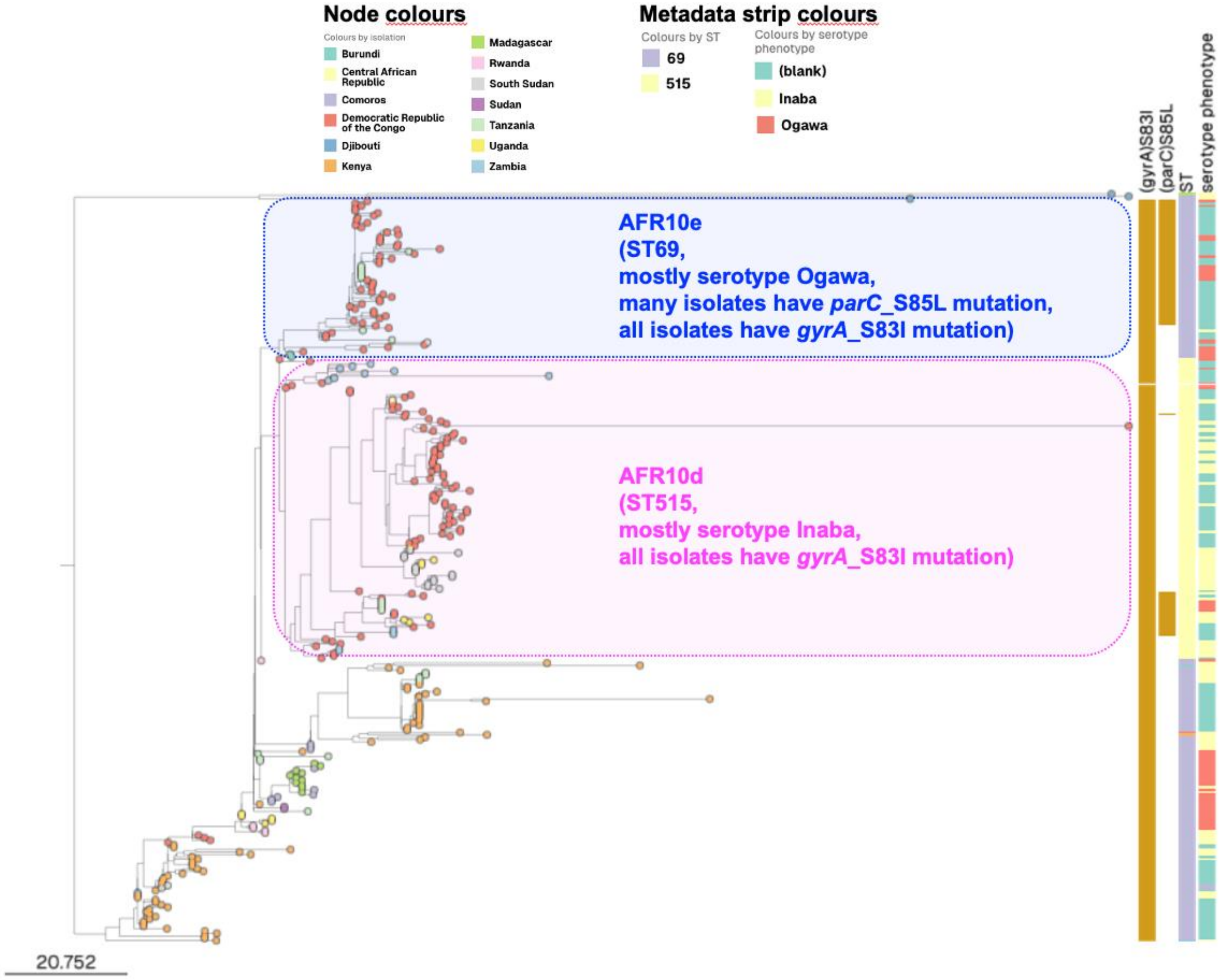


**Supplementary Figure 4. A phylogenetic tree of isolates belonging to the AFR10/T10 sublineage of 7PET, showing clades AFR10d and AFR10e.** Hounmanou *et al* 2023[60] described the AFR10d and AFR10e clades of AFR10/T10, which are found on the Democratic Republic of the Congo side of Lake Tanganyika. The tree was produced and plotted using Pathogenwatch[47] and includes all 313 AFR10/T10 sublineage genomes that are part of our curated dataset of 6014 genomes. The AFR10d and AFR10e subclades were identified here based on the discriminatory features described by Hounmanou *et al* 2023[60], namely the sequence type (ST), presence of a *parC*_S85L mutation, and the predominant serotype phenotype. The tree was midpoint-rooted. The scale-bar shows number of SNPs (single nucleotide polymorphisms) between isolates in their core genome sequences, as calculated by Pathogenwatch.

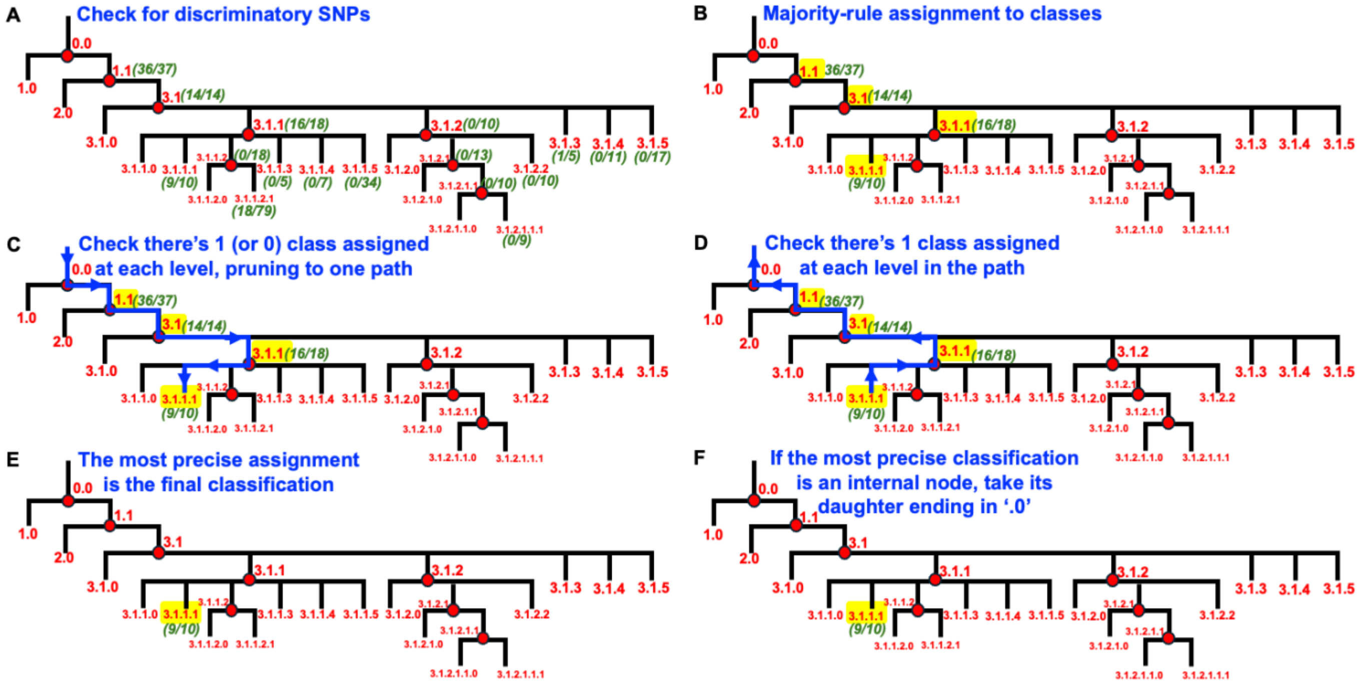


**Supplementary Figure 5. Our algorithm for classifying 7PET assemblies to Geno7PET classes, giving the example of isolate Sudan_2019_1[28], which is assigned to class 3.1.1.1 (sublineage AFR13/T13) by Geno7PET.** The algorithm has the following steps. **(A)** To check which discriminatory SNPs are present in the assembly, we use BLASTN[132] to search for each SNP site and 100 bp of flanking sequence. **(B)** We carry out an initial classification of the assembly, by assigning to it any Geno7PET classes for which we found ≥50% of the class’s discriminatory SNPs. **(C)** We traverse the tree from the root downwards to the node corresponding to the most precise assignment (i.e. the class assigned that is at the greatest distance from the root in terms of number of edges), pruning any class assignments that do not lie on a single root-to-most-precise-node path, and checking only one (or zero) class is assigned at each level of the hierarchy along that path. **(D)** We traverse the tree again, this time from the most-precise-node upwards to the root, checking that there is exactly one class assigned along the most-precise-node-to-root path at each level of the hierarchy. **(E)** The final classification for the assembly is taken to be its most precise assignment. **(F)** If this most precise assignment is an internal node, the assembly is assigned to a daughter class ending in ‘.0’, designed to capture isolates that cannot be confidently placed in any of its other daughter classes.

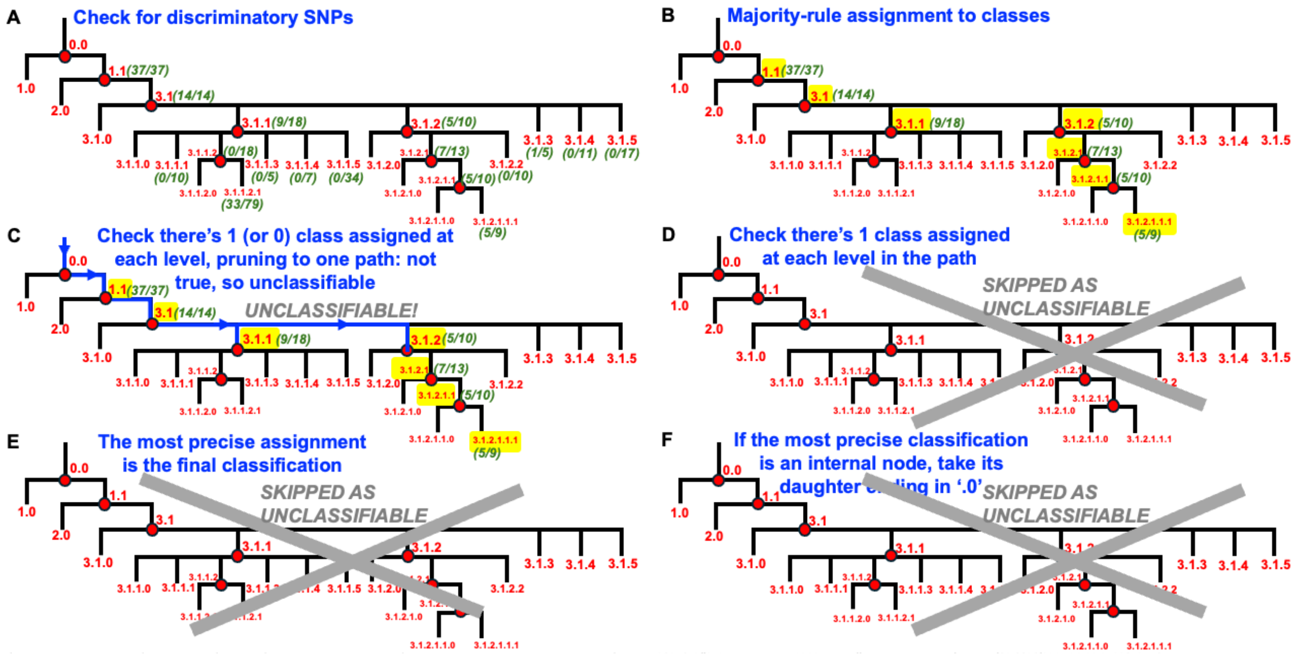


**Supplementary Figure 6. Our algorithm for classifying 7PET assemblies to Geno7PET classes, giving the example of isolate 31354_3#250[61], which is judged unclassifiable by Geno7PET. (A)** To check which discriminatory SNPs are present in the assembly, we use BLASTN[132] to search for each SNP site and 100 bp of flanking sequence. **(B)** We carry out an initial classification of the assembly, by assigning to it any Geno7PET classes for which we found $\geq 50\%$ of the class’s discriminatory SNPs. **(C)** We traverse the tree from the root downwards to the node corresponding to the most precise assignment (i.e. the class assigned that is at the greatest distance from the root in terms of number of edges), pruning any class assignments that do not lie on a single root-to-most-precise-node path, and checking only one (or zero) class is assigned at each level of the hierarchy along that path. **(D)** We traverse the tree again, this time from the most-precise-node upwards to the root, checking that there is exactly one class assigned along the most-precise-node-to-root path at each level of the hierarchy. **(E)** The final classification for the assembly is taken to be its most precise assignment. **(F)** If this most precise assignment is an internal node, the assembly is assigned to a daughter class ending in ‘.0’, designed to capture isolates that cannot be confidently placed in any of its other daughter classes.

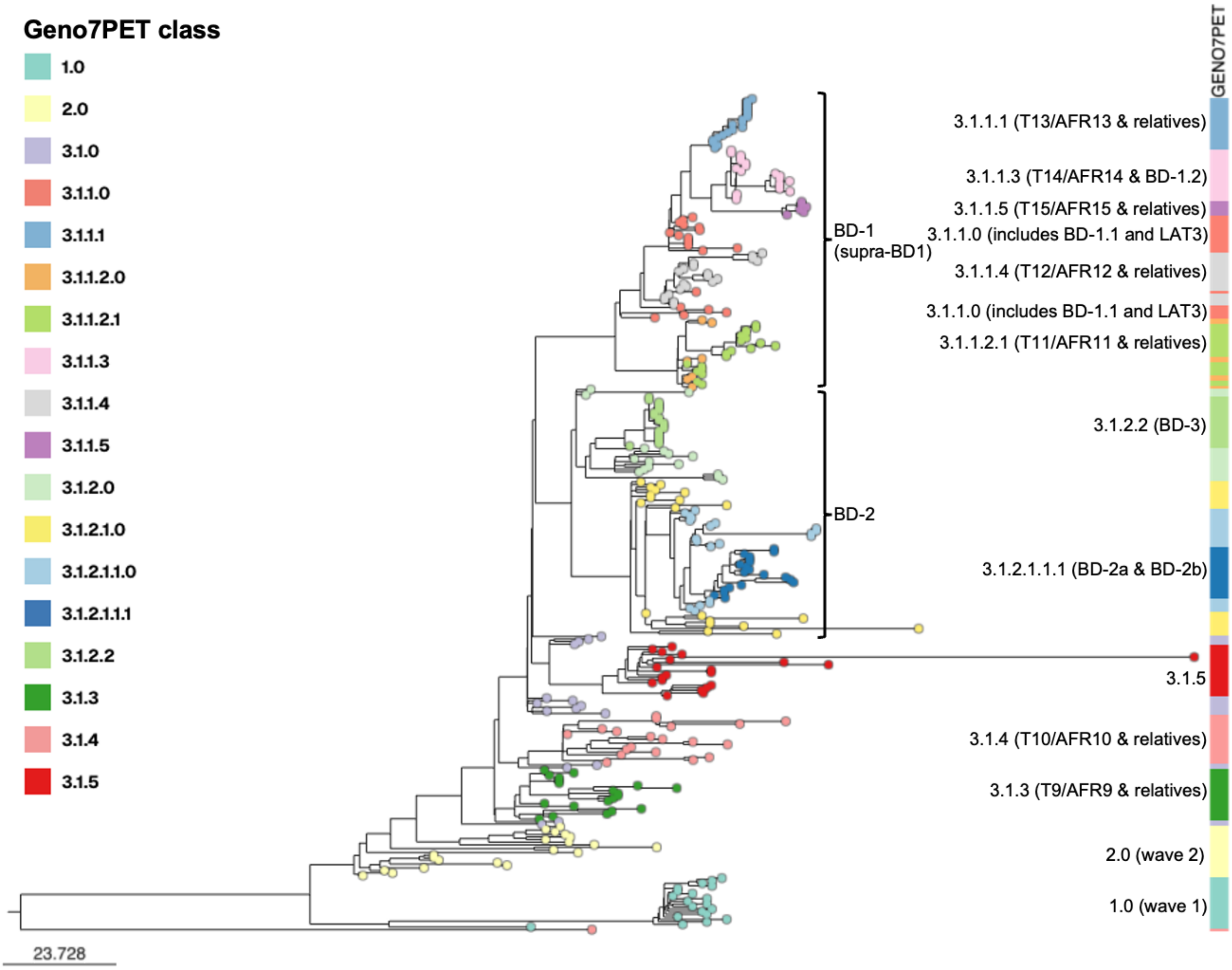



**Supplementary Figure 7. A phylogenetic tree of isolates belonging to 7PET sublineages.** The tree was produced using Pathogenwatch[47] and plotted using Microreact[105], and includes 328 *V. cholerae* isolates, which belong to the 7PET sublineages in our Geno7PET classification scheme. Ten isolates were selected at random from the isolates in each Geno7PET class in our Geno7PET training set (or if there were less than ten isolates for a particular class in the training set, all the isolates in that class in the training set were used). Sublineages are labelled using Geno7PET classifications, and also historical nomenclature[2,21,35,39,40,41,42,43]. The tree was rooted using four ‘pre-7PET’ isolates basal to the 7PET lineage (identified from Domman *et al* 2017[7]: isolates M66, MAK757, BX330286, NCTC_8457). The isolates included from other 7PET sublineages are listed in **Supplementary Table 4D**. The scale-bar shows number of SNPs (single nucleotide polymorphisms) between isolates in their core genome sequences, as calculated by Pathogenwatch.

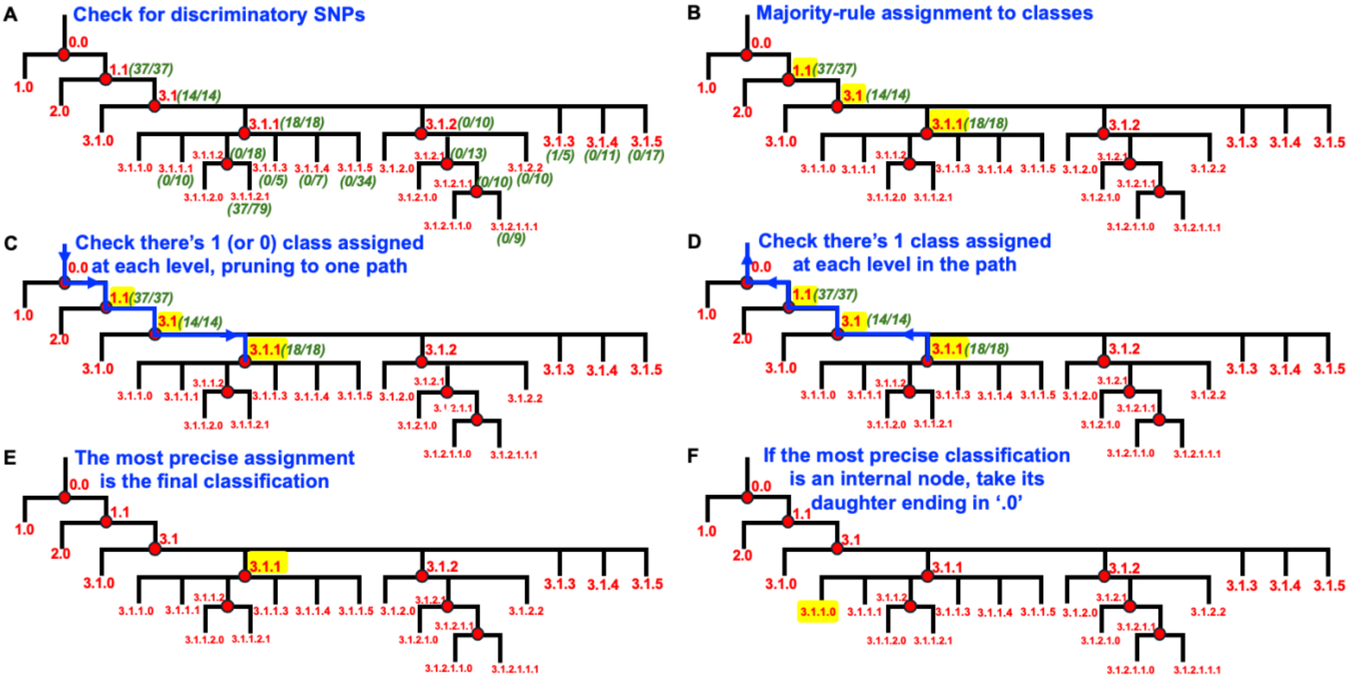


**Supplementary Figure 8. Our algorithm for classifying 7PET assemblies to Geno7PET classes, giving the example of isolate H22[22], which is assigned to class 3.1.1.0 (which includes the LAT3 and BD-1.1 sublineages, and other basal and unplaced sublineage BD-1 isolates). (A)** To check which discriminatory SNPs are present in the assembly, we use BLASTN[132] to search for each SNP site and 100 bp of flanking sequence. **(B)** We carry out an initial classification of the assembly, by assigning to it any Geno7PET classes for which we found ≥50% of the class’s discriminatory SNPs. **(C)** We traverse the tree from the root downwards to the node corresponding to the most precise assignment (i.e. the class assigned that is at the greatest distance from the root in terms of number of edges), pruning any class assignments that do not lie on a single root-to-most-precise-node path, and checking only one (or zero) class is assigned at each level of the hierarchy along that path. **(D)** We traverse the tree again, this time from the most-precise-node upwards to the root, checking that there is exactly one class assigned along the most-precise-node-to-root path at each level of the hierarchy. **(E)** The final classification for the assembly is taken to be its most precise assignment. **(F)** If this most precise assignment is an internal node, the assembly is assigned to a daughter class ending in ‘.0’, designed to capture isolates that cannot be confidently placed in any of its other daughter classes.

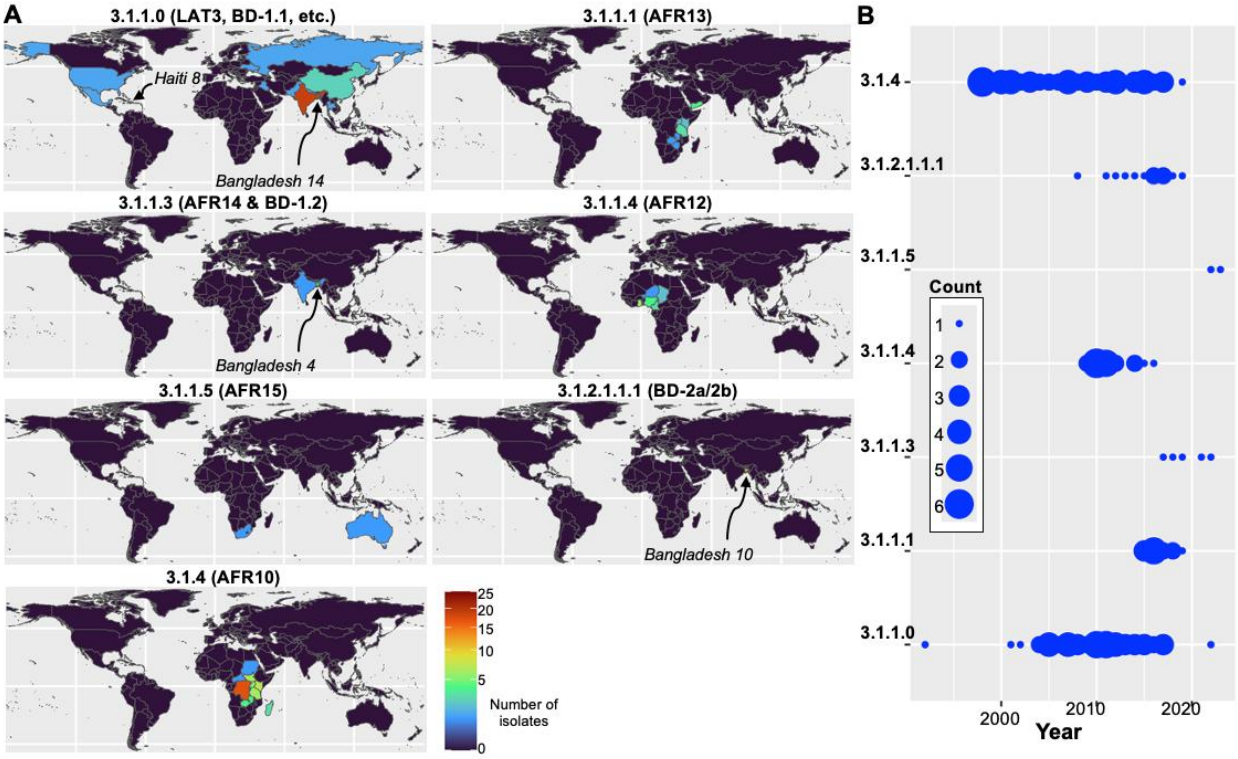


**Supplementary Figure 9. Geographical distribution (A), and distribution of isolation dates (B), of currently circulating 7PET sublineages, based on our curated dataset of 6014 genomes.** Sublineages represented by isolates collected from 2016 onwards were included. Where groups of isolates from the same country and year belonged to the same sublineage, this was classified as an ‘outbreak’ and the group was only represented once. Note that although the AFR14/T14 (3.1.1.3) sublineage spread from Asia to Africa[40], there were no African AFR14/T14 genomes included in our curated dataset of 6014 genomes. The AFR15/T15 (3.1.15) sublineage also spread from Asia to Africa (where it caused large outbreaks[139], not included in our curated dataset), as well as to Australia where it caused a small number of travel-associated cases[140]. Similarly, the LAT3 (3.1.1.0) sublineage was carried to the USA by a traveller who had been in Haiti[20].

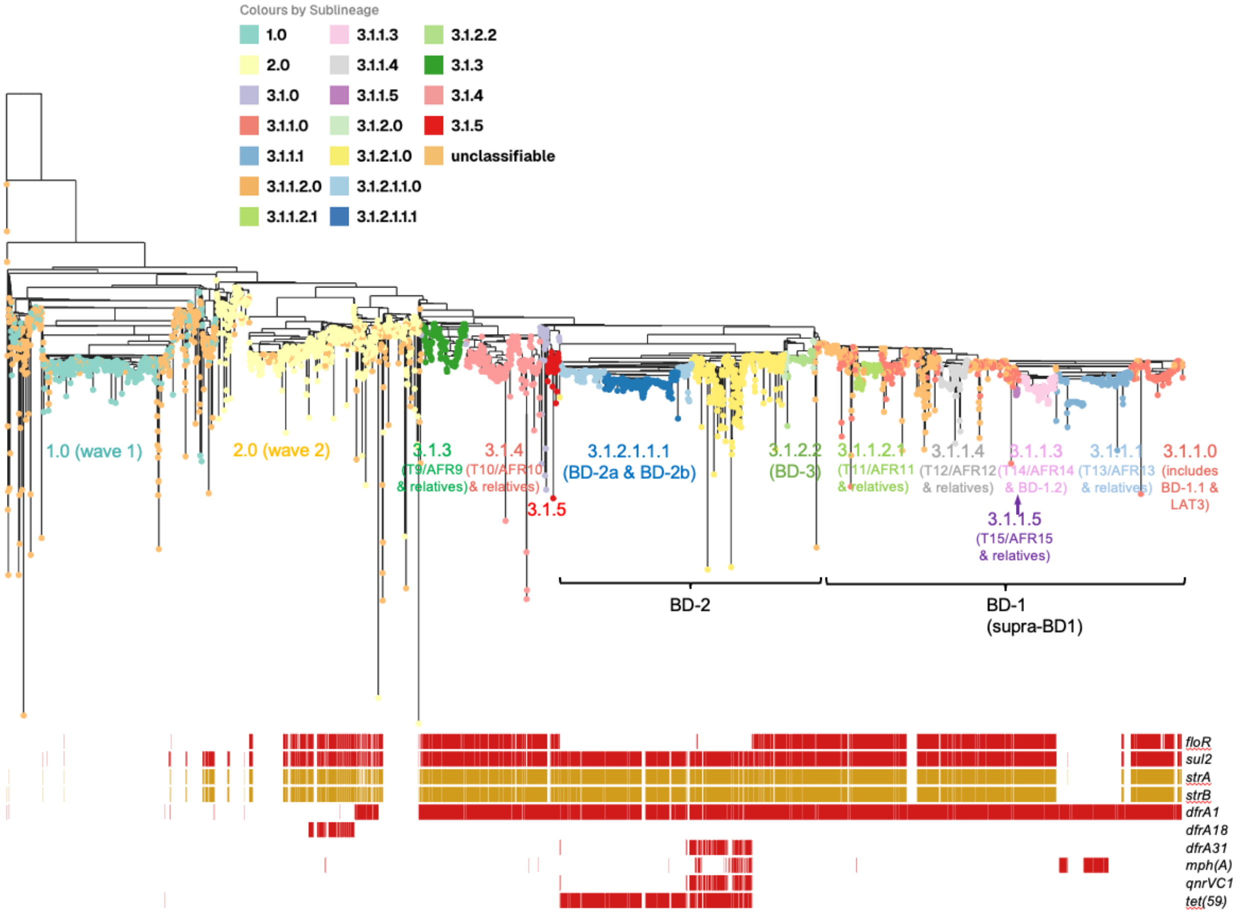


**Supplementary Figure 10. Antimicrobial resistance genes encoded on integrative conjugative elements (ICEs) in 7PET isolates from our curated dataset of 6014 genomes.** The tree was produced and plotted using Pathogenwatch[47] and includes all *V. cholerae* isolates that belong to the 7PET lineage (i.e. PopPUNK cluster 1) from our curated dataset of 6014 genomes. Nodes are coloured by their Geno7PET sublineage classifications. The tree was rooted using a clade of 12 isolates that belonged to PopPUNK cluster 1 and that included four ‘pre-7PET’ isolates basal to the 7PET lineage (identified from Domman *et al* 2017[7]: isolates M66, MAK757, BX330286, NCTC_8457); these 12 isolates are not shown in the tree. The metadata strips show antimicrobial resistance genes predicted using Pathogenwatch. The scale-bar shows number of SNPs (single nucleotide polymorphisms) between isolates in their core genome sequences, as calculated by Pathogenwatch. Mutreja *et al* 2011[2] and Spagnoletti *et al* 2014[69] inferred that SXT-R391 family ICE elements have been independently gained two times in the evolution of 7PET: SXT in the O139 sublineage of wave 2 7PET, and ICEVchInd5 near the root of wave 3 7PET. Both ICEVchInd5 and SXT contained resistance genes *floR*, *sul2*, *strAB*, while SXT has *dfrA18*, and ICEVchInd5 has *dfrA1 (*or *dfrA31* in the BD-2 sublineage of 7PET). The BD-2 sublineage has a version of ICEVchInd5 that has acquired *tet(59)*, *qnrVC1* and *mph(A)* genes in its ICEVchInd5 element[71]. Note that the *mph(A)* genes in the T13/AFR13 sublineage are plasmid-encoded[23].

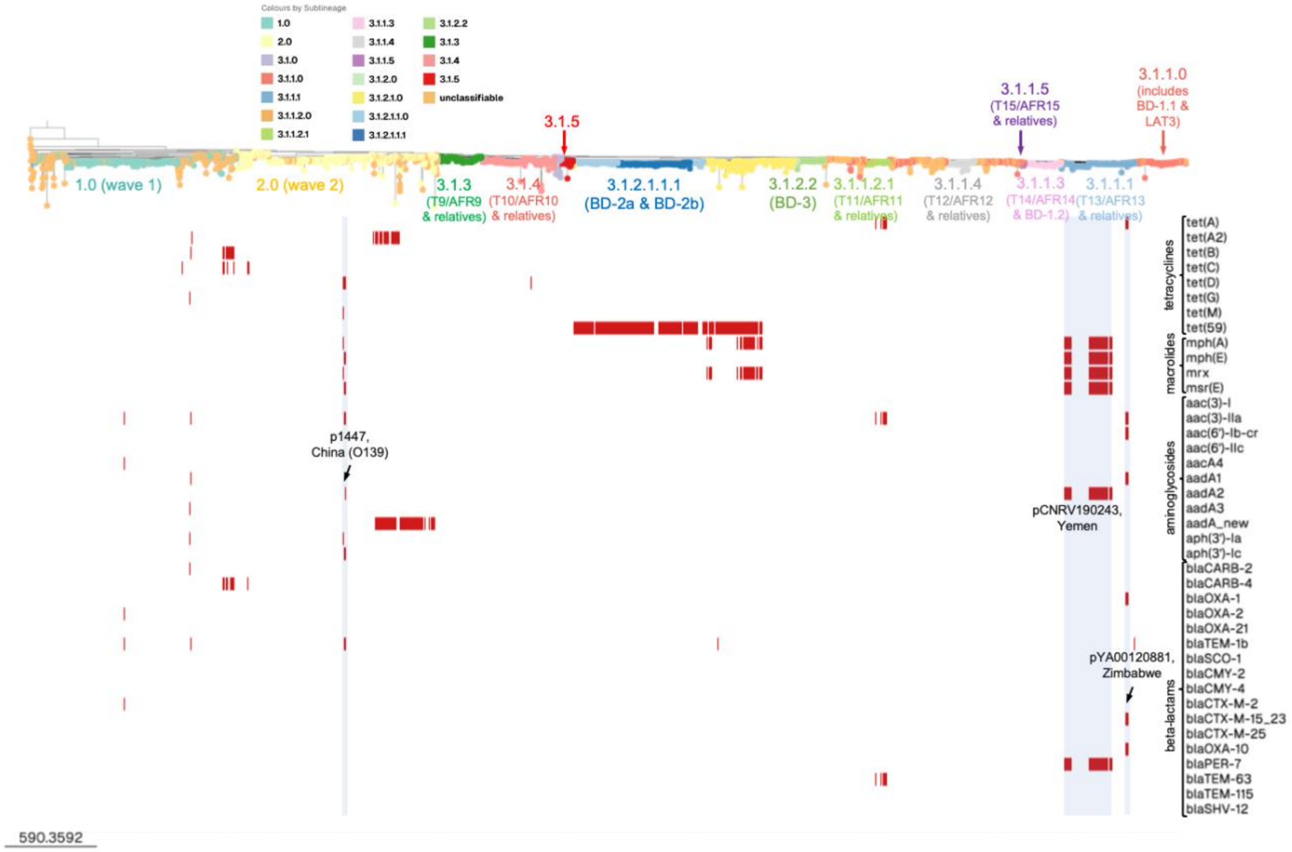


**Supplementary Figure 11. Antimicrobial resistance genes encoded on plasmids in 7PET isolates from our curated dataset of 6014 genomes.** The tree was produced and plotted using Pathogenwatch[47] and includes all *V. cholerae* isolates that belong to the 7PET lineage (i.e. PopPUNK cluster 1) in our curated dataset of 6014 genomes. Nodes are coloured by their Geno7PET sublineage classifications. The tree was rooted using a clade of 12 isolates that belonged to PopPUNK cluster 1 and that included four ‘pre-7PET’ isolates basal to the 7PET lineage (identified from Domman *et al* 2017[7]: isolates M66, MAK757, BX330286, NCTC_8457); these 12 isolates are not shown in the tree. The metadata strips show antimicrobial resistance genes predicted using Pathogenwatch. For simplicity, only genes predicted to confer resistance to four classes of antimicrobial (tetracyclines, macrolides, aminoglycosides and beta-lactams) are included. The scale-bar shows number of SNPs (single nucleotide polymorphisms) between isolates in their core genome sequences, as calculated by Pathogenwatch. Genes known to be carried on plasmids p1447, pCNRV190243 and pYA00120881, identified in China, Yemen and Zimbabwe respectively[23,67,73], are highlighted.

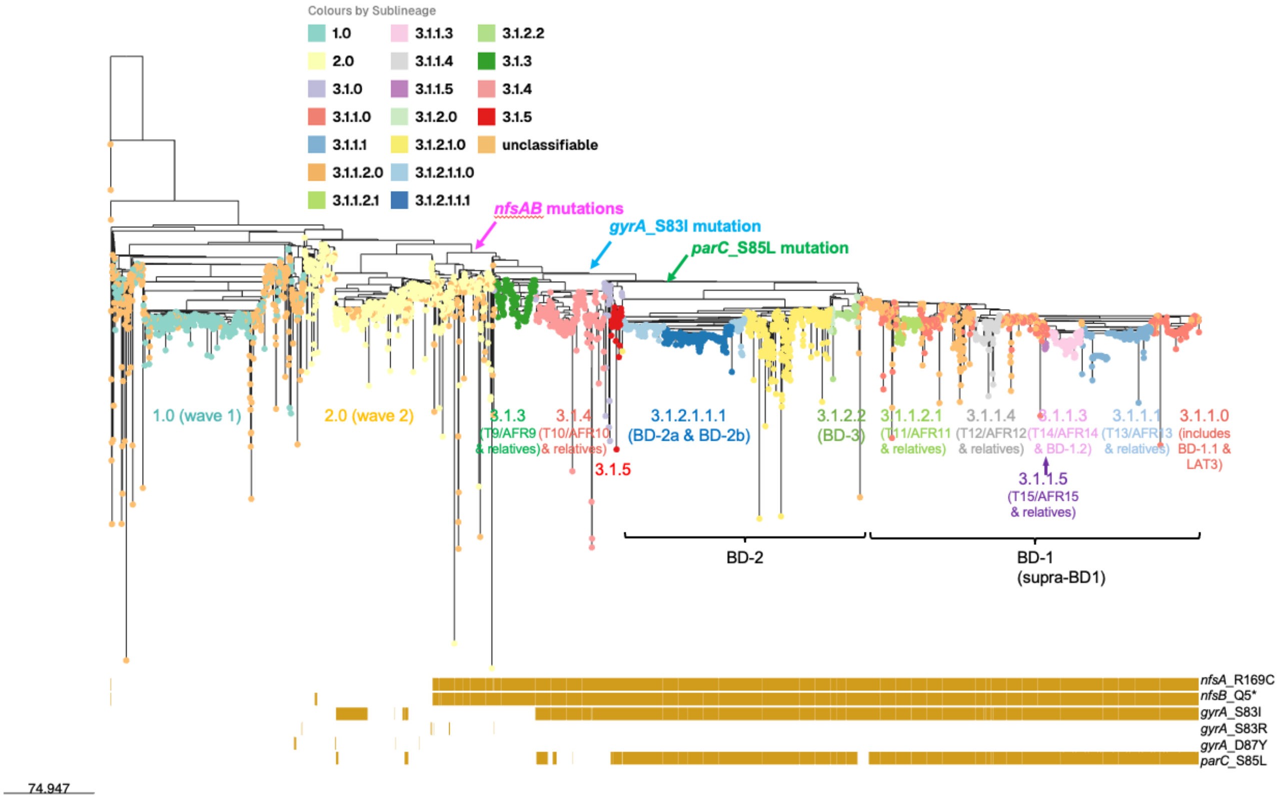


**Supplementary Figure 12. Chromosomal gene mutations that are predicted to confer antimicrobial resistance, in 7PET isolates from our curated dataset of 6014 genomes.** The tree was produced and plotted using Pathogenwatch[47] and includes all *V. cholerae* isolates that belong to the 7PET lineage (i.e. PopPUNK cluster 1) in our curated dataset of 6014 genomes. Nodes are coloured by their Geno7PET sublineage classifications. The tree was rooted using a clade of 12 isolates that belonged to PopPUNK cluster 1 and that included four ‘pre-7PET’ isolates basal to the 7PET lineage (identified from Domman *et al* 2017[7]: isolates M66, MAK757, BX330286, NCTC_8457); these 12 isolates are not shown in the tree. The metadata strips show antimicrobial resistance mutations predicted using Pathogenwatch. The scale-bar shows number of SNPs (single nucleotide polymorphisms) between isolates in their core genome sequences, as calculated by Pathogenwatch. Mutations in the *nfsAB* genes, predicted to confer resistance to nitrofurans, were previously reported in wave 3 7PET isolates[21]. We find that these mutations occurred in the last common ancestor of wave 3 and late wave 2 7PET sublineages) (pink arrow). A *gyrA*_S83I mutation, predicted to confer resistance to quinolones, occurred in early wave 3 (blue arrow), and is carried by most wave 3 isolates except for T9/AFR9 isolates. A *parC*_S85L mutation, also predicted to confer resistance to quinolones, also previously reported in wave 3 7PET isolates[21], is found in unnamed Asian sublineage 3.1.5, BD-1 and BD-2, and may have occurred in a last common ancestor of 3.1.5, BD-1 and BD-2 (green arrow).

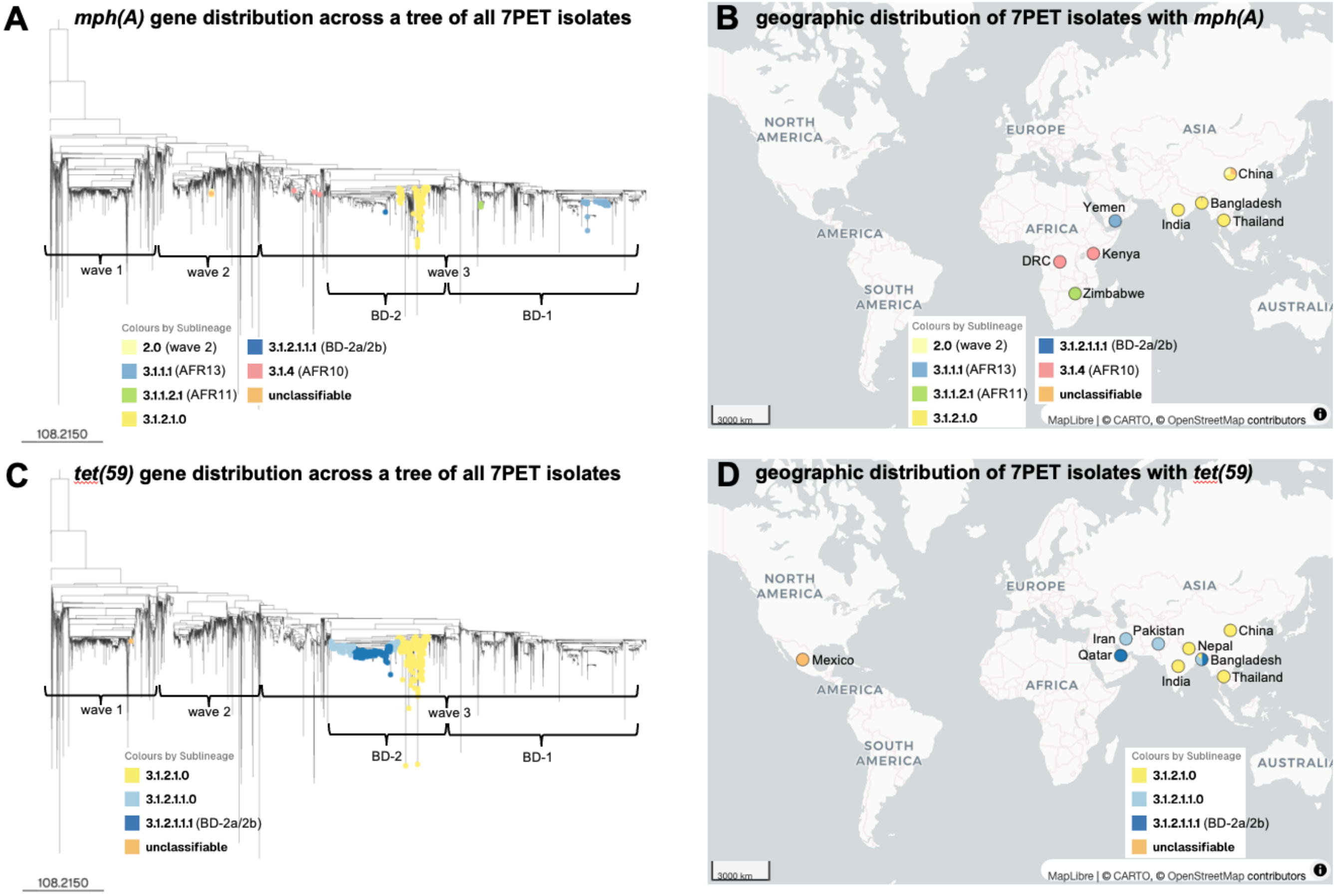


**Supplementary Figure 13. Geographic distribution of 7PET isolates with the key antimicrobial resistance genes *mph(A)* and/or *tet(59)*, based on our curated dataset of 6014 genomes.** The *mph(A)* and *tet(59)* genes are predicted to confer resistance to macrolides and tetracyclines, respectively, two classes of antimicrobials recommended by the WHO for treatment of the most vulnerable cholera patients. **(A)** shows the distribution of the *mph(A)* gene across the tree of all 7PET isolates; **(B)** shows the geographic distribution of 7PET isolates with the *mph(A)* gene; **(C)** shows the distribution of the *tet(59)* gene across the tree of all 7PET isolates, and **(D)** shows the geographic distribution of 7PET isolates with the *tet(59)* gene. The trees were produced and plotted using Pathogenwatch[47] and include all 7PET (PopPUNK cluster 1) *V. cholerae* isolates in our curated dataset of 6014 genomes. Nodes with the *mph(A)/tet(59)* resistance genes in the tree are coloured by their Geno7PET classifications. The trees were rooted using a clade of 12 isolates that belonged to PopPUNK cluster 1 and that included four ‘pre-7PET’ isolates basal to the 7PET lineage (identified from Domman *et al* 2017[7]: isolates M66, MAK757, BX330286, NCTC_8457); these 12 isolates are not shown in the tree. The scale-bars show number of SNPs (single nucleotide polymorphisms) between isolates in their core genome sequences, as calculated by Pathogenwatch. The maps were generated using Pathogenwatch.

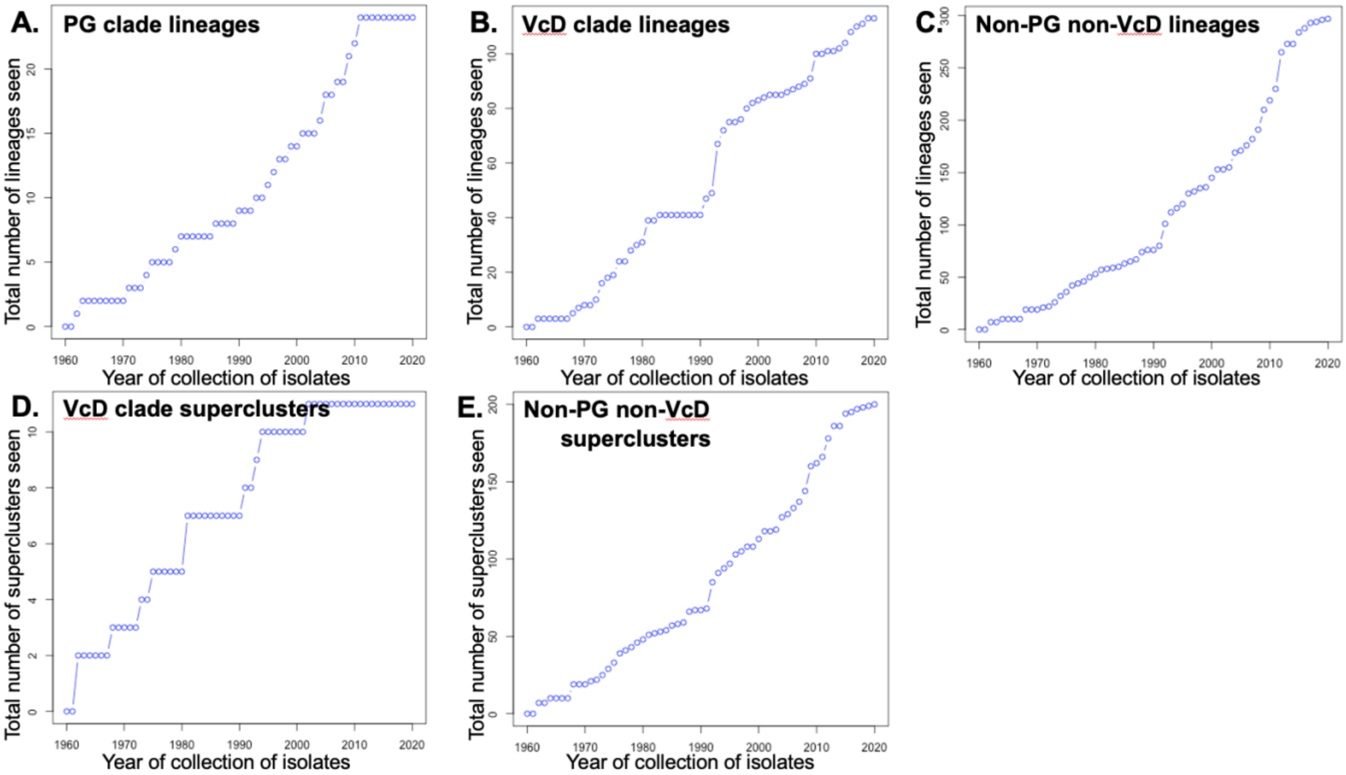


**Supplementary Figure 14. The cumulative number of lineages and superclusters seen amongst collected *V. cholerae* isolates in our curated dataset of 6014 genomes, versus the year of collection.** **(A)** shows lineages for PG clade isolates **(B)** shows lineages (PopPUNK clusters) for VcD clade isolates, **(C)** shows lineages for non-PG non-VcD isolates (excluding *V. paracholerae/tarriae*), **(D)** shows superclusters (from PopPUNK) for VcD clade isolates, and **(E)** shows superclusters for non-PG non-VcD isolates (excluding *V. paracholerae/tarriae*). The number of lineages (or superclusters) is the number of PopPUNK clusters (or PopPUNK superclusters) observed amongst isolates collected up until a particular date. While the most recent isolate in our curated dataset of 6014 genomes was collected in 2023, here we only included isolates collected up until 2020, because our dataset includes relatively few isolates collected in the 2020s. Note that all PG clade isolates belong to one supercluster, so we have not shown a plot of the number of PG clade superclusters versus time.

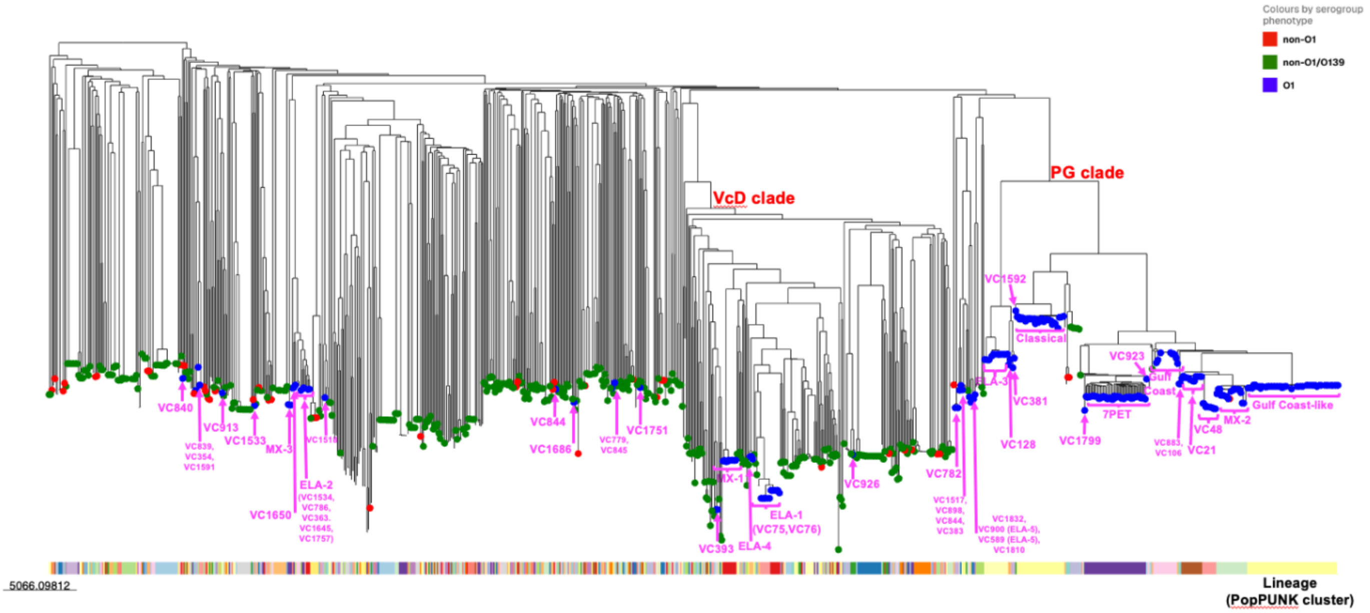


**Supplementary Figure 15. A phylogenetic tree of the 1026 non-7PET *V. cholerae* isolates in our curated dataset of 6014 genomes, highlighting isolates with O1 serogroup phenotypes.** The tree was produced using Pathogenwatch[47] and plotted using Microreact[105]. Nodes are coloured by their serogroup phenotypes from laboratory experiments, derived from the original publications, in which the serogroup of an isolate was described either as O1, or O139, or ‘non-O1’ (meaning the authors found from laboratory experiments that the serogroup was not O1 but did not know the specific serogroup), or ‘non-O1/O139’ (the authors found from laboratory experiments that the serogroup was not O1 or O139 but did not know the specific serogroup), or a specific serogroup (e.g. O183). Where a specific serogroup was given in the original publication (e.g. O183), and it was not O1 or O139, we have shown it as ‘non-O1/O139’ here for simplicity. The metadata strip below the tree shows the lineages (PopPUNK clusters) to which isolates belong. There are 266 phenotype O1 isolates that belong to 47 different non-7PET lineages (PopPUNK clusters), which are labelled in pink; for convenience, some lineages that are nearby in the image are listed as a group (in pink text), but this does not imply that they form a monophyletic clade. The tree was rooted using the *V. paracholerae* and *V. tarriae* isolates as the outgroups (not shown in the tree). The scale-bar shows number of SNPs (single nucleotide polymorphisms) between isolates in their core genome sequences, as calculated by Pathogenwatch. The clade of 43 isolates labelled ‘7PET’ are actually not non-7PET; they are 7PET genomes sequenced using early ONT technology by Ekeng *et al* 2021[104], which PopPUNK did not assign to the 7PET PopPUNK cluster VC1 because they had a high rate of sequencing errors. Two large named *V. cholerae* clades, the PG clade[53] and the VcD clade[23] are labelled.

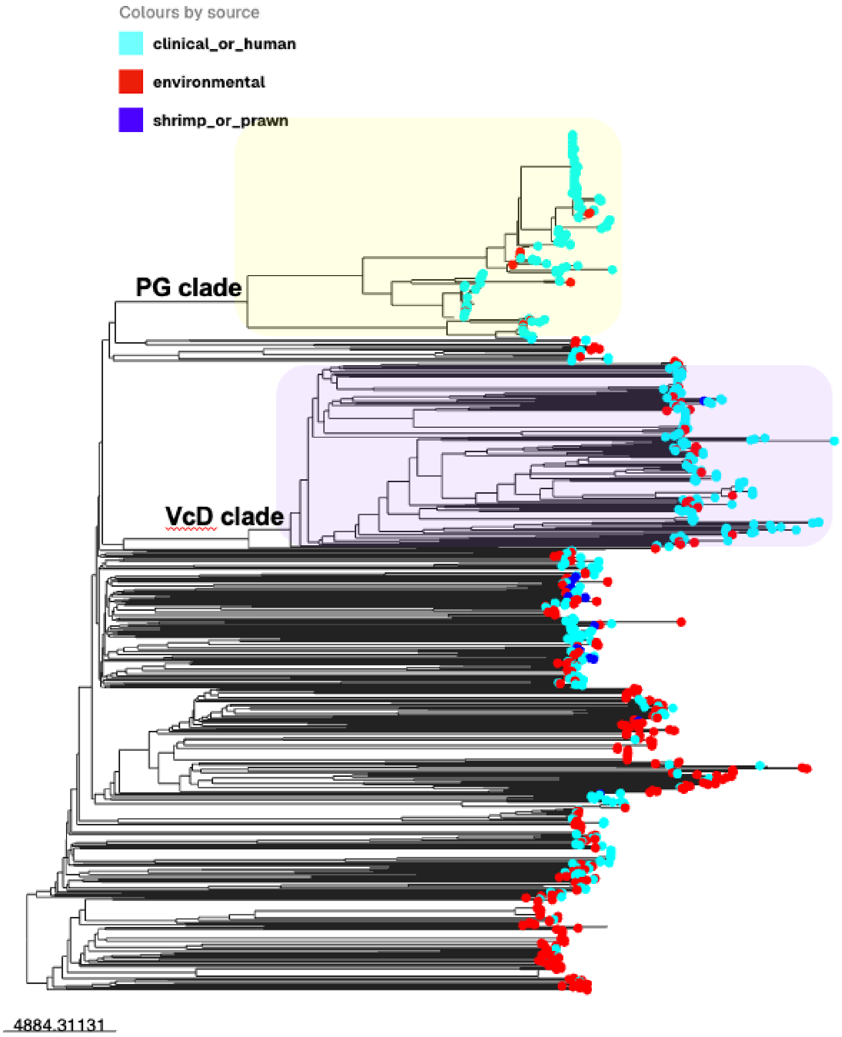



**Supplementary Figure 16. A phylogenetic tree of the 1026 non-7PET *V. cholerae* isolates in our curated dataset of 6014 genomes, highlighting isolates collected from different sources.** The tree was produced using Pathogenwatch[47] and plotted using Microreact[105]. The nodes are coloured by the source of the isolate. The tree was rooted using the *Vibrio paracholerae* and *V. tarriae* isolates as the outgroups. *V. paracholerae* and *V. tarriae* genomes were identified using our PopPUNK database for superclusters (see **Methods**). The scale-bar shows number of SNPs (single nucleotide polymorphisms) between isolates in their core genome sequences, as calculated by Pathogenwatch. Two large named *V. cholerae* clades, the PG clade[53] and the VcD clade[23] are labelled.

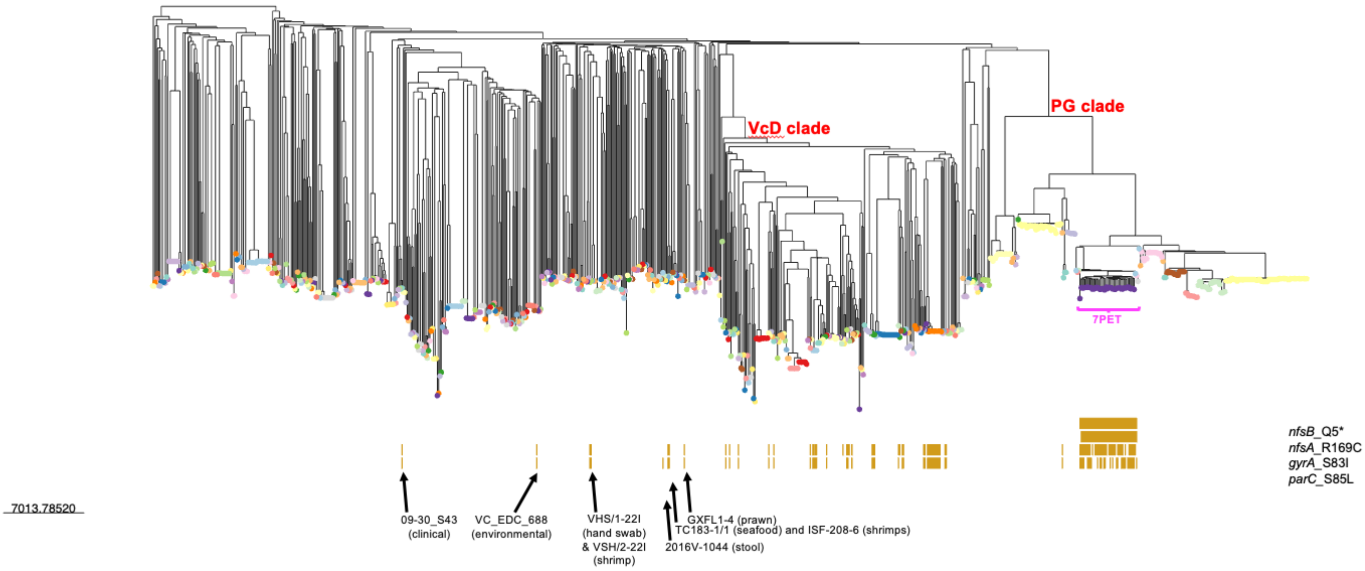


**Supplementary Figure 17. Chromosomal gene mutations that are predicted to confer antimicrobial resistance, in non-7PET isolates in our curated dataset of 6014 genomes.** The tree was produced and plotted using Pathogenwatch[47] and includes all *V. cholerae* isolates that belong to non-7PET lineages (i.e. all isolates except PopPUNK cluster 1) in our curated dataset of 6014 genomes. Nodes are coloured by their lineage (PopPUNK cluster). The tree was rooted using the *V. paracholerae* and *V. tarriae* isolates as the outgroups (not shown in the tree). The metadata strips show antimicrobial resistance mutations predicted using Pathogenwatch. The scale-bar shows number of SNPs (single nucleotide polymorphisms) between isolates in their core genome sequences, as calculated by Pathogenwatch. The clade of 43 isolates labelled 7PET are actually not non-7PET; they are 7PET genomes sequenced using early ONT technology by Ekeng *et al* 2021[104], which PopPUNK did not assign to the 7PET PopPUNK cluster VC1 because they had a high rate of sequencing errors. Two large named *V. cholerae* clades, the PG clade[53] and the VcD clade[23] are labelled. Non-PG/VcD clade non-7PET isolates with AMR mutations are also labelled, and the source of the isolates shown (black arrows).

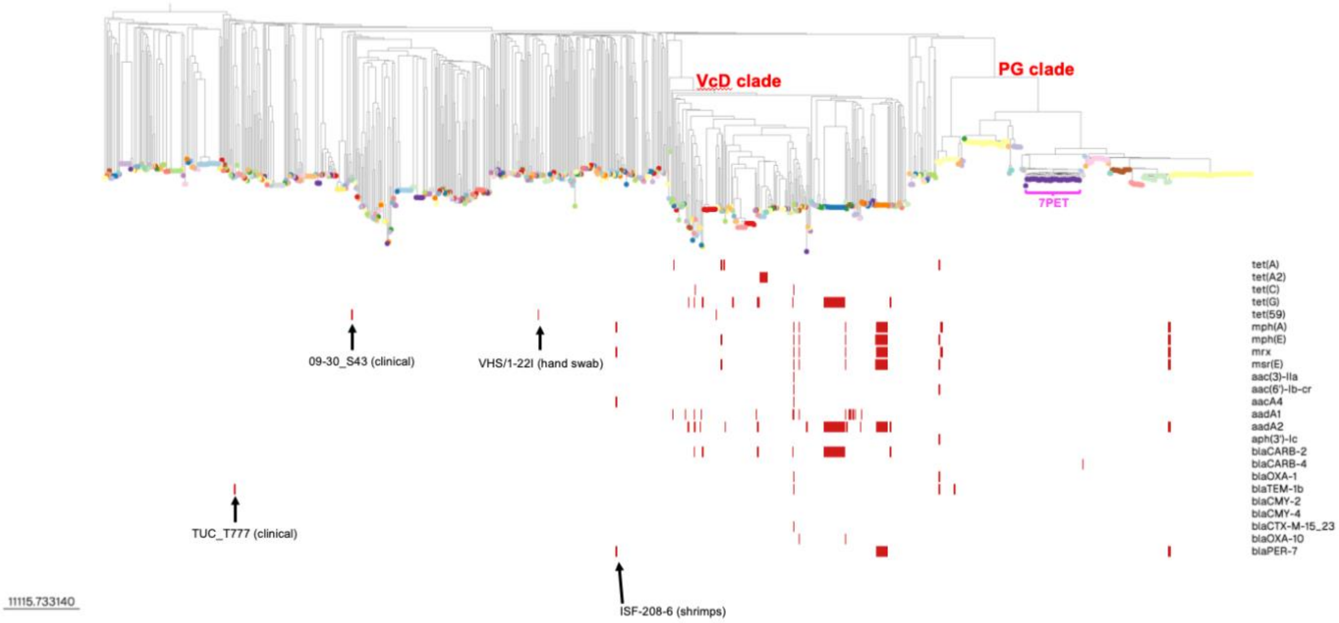


**Supplementary Figure 18. Antimicrobial resistance genes in non-7PET isolates in our curated dataset of 6014 genomes.** The tree was produced and plotted using Pathogenwatch[47] and includes all *V. cholerae* isolates that belong to non-7PET lineages (i.e. all isolates except PopPUNK cluster 1) in our curated dataset of 6014 genomes. Nodes are coloured by their lineage (PopPUNK cluster). The tree was rooted using the *V. paracholerae* and *V. tarriae* isolates as the outgroups (not shown in the tree). The metadata strips show antimicrobial resistance genes predicted using Pathogenwatch. For simplicity, only genes predicted to confer resistance to four classes of antimicrobial (tetracyclines, macrolides, aminoglycosides and beta-lactams) are included. The scale-bar shows number of SNPs (single nucleotide polymorphisms) between isolates in their core genome sequences, as calculated by Pathogenwatch. The clade of 43 isolates labelled 7PET are actually not non-7PET; they are 7PET genomes sequenced using early ONT technology by Ekeng *et al* 2021[104], which PopPUNK did not assign to the 7PET PopPUNK cluster VC1 because they had a high rate of sequencing errors. Two large named *V. cholerae* clades, the PG clade[53] and the VcD clade[23] are labelled. Non-PG/VcD clade non-7PET isolates with AMR genes are also labelled, and the source of the isolates shown (black arrows).

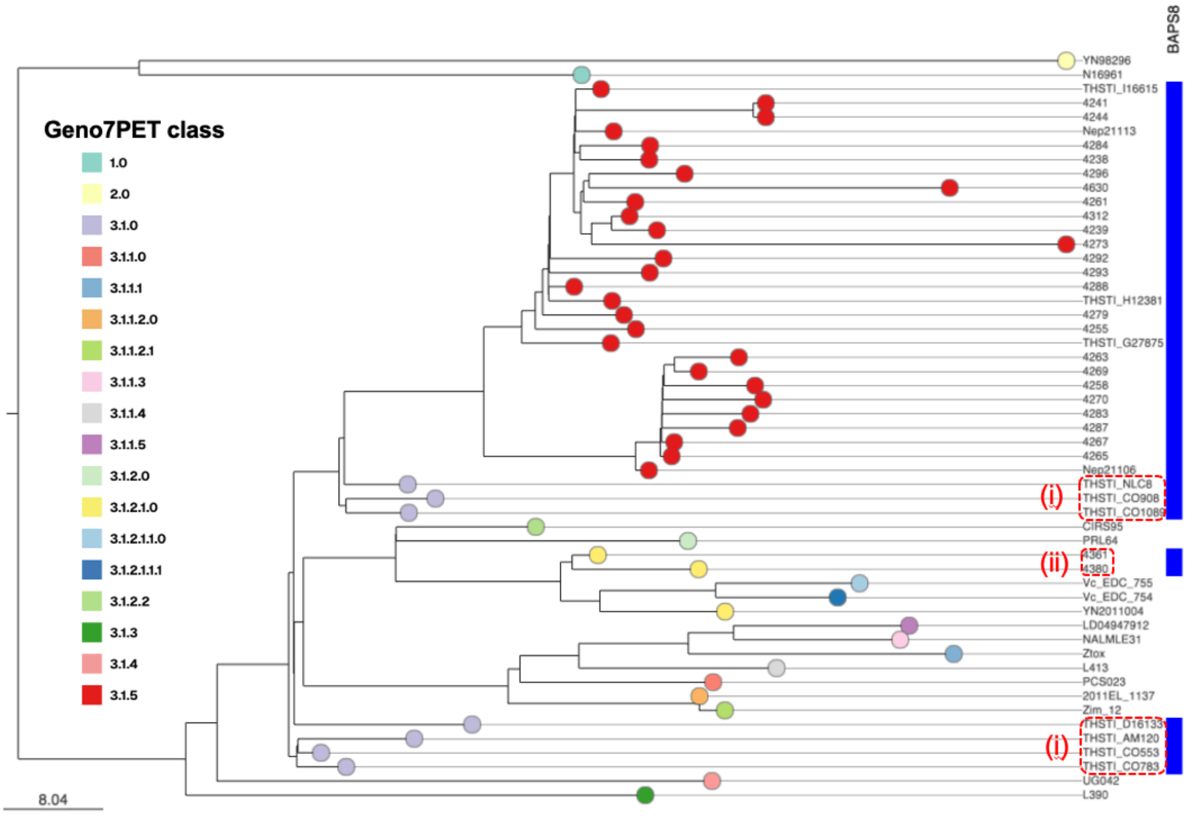


**Supplementary Figure 19. An example of how we investigated a discrepancy between Geno7PET’s sublineage classifications and the training data used for Geno7PET, using a phylogenetic tree of 37 isolates in BAPS cluster 8 of Taylor-Brown *et al* 2023[38] and 16 representatives of diverse 7PET sublineages.** The tree was produced using Pathogenwatch[47] and plotted using Microreact[105]. Nodes are coloured by their Geno7PET class. The tree was midpoint-rooted. The scale-bar shows number of SNPs (single nucleotide polymorphisms) between isolates in their core genome sequences, as calculated by Pathogenwatch. The 37 isolates that belong to BAPS cluster 8 in Taylor-Brown *et al* 2023[38] are indicated by the blue metadata strip on the right. Of these, 28 were assigned by Geno7PET to class 3.1.5. Of the remaining 9, (i) seven isolates were assigned to class 3.1.0 (see two red dashed boxes labelled (i)) and were placed outside the 3.1.5 clade in the tree; and (ii) two isolates (4361 and 4360) were assigned to class 3.1.2.1.0 (see red dashed box labelled (ii)) and were placed in a clade with other 3.1.2.1.0 isolates in the tree. This analysis revealed that the 9 isolates that belonged to BAPS cluster 8 but were not classified as Geno7PET 3.1.5 did belong to the same 7PET sublineage as the 37 BAPS cluster 8 isolates that were classified as Geno7PET 3.1.5. We concluded based on this phylogenetic analysis that the discrepancy between Geno7PET classifications and the curated sublineages in the Geno7PET training dataset, was due to errors in the curated sublineages in the Geno7PET training set.
