## Supplementary Methods for "A genomic surveillance platform and high-precision typing schemes for *Vibrio cholerae* and its pandemic lineage"

***Global dataset of* V. cholerae *genomes and metadata.*** To create a high-quality dataset of *V. cholerae* genomes and associated metadata, we identified 126 scientific papers that had published *V. cholerae* genome sequences (**Supplementary Table 1A**). We focussed on published genomes to respect genomic data generators’ right to first publication, and also because published genomes usually have high-quality metadata available in the corresponding papers. Our dataset consisted of 6012 genomes published in the 126 papers (**Supplementary Table 1A**); and two unpublished genomes that are commonly included in *V. cholerae* genome analyses, for isolates INDRE911 and RC27 (RefSeq GCF_000176435.1 and GCF_000176395.1, respectively, both submitted by Los Alamos National Laboratory in 2009). Metadata for the genomes was manually curated from the original papers, and included isolate names and alternative names for isolates, date and country of collection of the isolates, source (e.g. environmental or clinical), and any laboratory phenotype data such as serotype, serogroup, biotype, and antimicrobial resistance testing results. We recorded antimicrobial resistance test results using abbreviations for antimicrobials recommended by the journal *Antimicrobial Agents and Chemotherapy*[141], and additional abbreviations given in **Supplementary Table 8**.

Genome assemblies were preferentially taken from GenBank[113] or RefSeq[114], or if there was no GenBank/RefSeq accession then taken from the European Nucleotide Archive (ENA)[115], or in a few cases from other websites where the authors had deposited them (e.g. https://github.com/ or https://figshare.com/). Where the same isolate had been sequenced or assembled in several papers, we tried to take the highest quality assembly (see **Supplementary Table 1A** column H). If there was no publicly available assembly for an isolate, we created an assembly. The details of assemblies that we generated for isolates are given in **Supplementary Table 1A** column I.

For isolates with paired-end Illumina short reads, we created an assembly using either (i) an assembly pipeline developed at Sanger[142] using either SPAdes v3.10.0[116] with option ‘--careful--cov-cutoff auto’, or Velvet version 1.2.09[117] using option ‘-shortPaired’; or (ii) an alternative assembly pipeline developed at Sanger based on Unicycler version 0.4.8[118] in paired-end short read only mode, with default polishing; or (iii) the Pathogenwatch assembly pipeline (https://cgps.gitbook.io/pathogenwatch/technical-descriptions-of-analysis-tools/genome-assembly).

Isolates with single-end Illumina reads (from Katz et al 2013[20]) or single-end IonTorrent reads (from Dutilh et al 2014[143]) were assembled using Unicycler version 0.5.0[118] (standalone) in single short read mode, with default polishing.

Isolates with Oxford Nanopore long reads (from Ekeng et al 2021[104]) were assembled using an assembly pipeline based on Dragonflye[119](with chopper version 0.5.0 with parameters ‘-l 1000 -q 8’, flye version 2.9.2 with parameter ‘--nano-raw’, racon version 1.3.3, and medaka version 1.8.0 with model ‘r941_min_hac_g507’).

There were eight isolates with published raw sequence data that we were not able to assemble; we attempted assembly but the assembly process failed (**Supplementary Table 1A**, columns F, G).

To ensure that only high-quality assemblies were included in the final dataset, we carried out some quality control steps as follows, using criteria suggested by Argimón et al 2021[45]. That is, 95 *V. cholerae* genomes published in papers were excluded because (i) they had more than 700 contigs; or (ii) a GC content below the smallest GC content (41.27%) or above the largest

GC content (48.56%) of the *V. cholerae* genomes in RefSeq[114] (1530 genomes as of $24^{th}$ February 2022); or (iii) a total length that was <10% smaller than the smallest genome (3,644,171 bp) or >10% larger than the largest *V. cholerae* genome (4,824,729 bp) in RefSeq (i.e., <3,279,754 bp or >5,307,202 bp) (**Supplementary Table 1A**, columns F, G); (iv) we also discarded an additional 20 assemblies that were classified as species other than *V. cholerae* by Pathogenwatch’s species prediction tool, Speciator (https://cgps.gitbook.io/pathogenwatch/technical-descriptions-of-analysis-tools/speciator).

The countries where isolates were collected were plotted using R packages ggplot2 v. 3.5.1[144], sf v. 1.0.22[145], rnaturalearth v. 1.1.0 and rnaturalearthdata v. 1.0.0[146].

***Initial PopPUNK database for*** **V. cholerae** ***lineages.*** To identify lineages of *V. cholerae* from across the whole species, a database of *V. cholerae* clusters was built using PopPUNK[49] version 2.6.0, using the 148 diverse *V. cholerae* isolates in the phylogenetic tree in Supp. Fig. 2 of Domman *et al* 2017[7]. The parameters ‘--min-k 15 --max-k 35 --length-range 3000000 6000000 --max-a-dist 0.99’ were used in the ‘poppunk --create-db’ command. PopPUNK identified 60 *V. cholerae* lineages, by using a core ($\pi$) distance threshold of 0.001 (‘poppunk --fit-model threshold --threshold 0.001’). This core ($\pi$) distance threshold was chosen by trial-and-error because it was found to separate closely related lineages that had previously been manually identified and named in the literature, such as 7PET, Gulf Coast, Classical, MX-1, MX-2, MX-3, ELA-3, and ELA-4 (see named lineages in Supp. Fig. 2 in Domman *et al* 2017[7]). The Microreact project https://microreact.org/project/oRRUJsjaYFyZZRQxLiuQz9-vcholeraedb1 shows a tree built by PopPUNK (using ‘poppunk_visualise’) for the 148 isolates, and adjacent to the tree are shown the PopPUNK clusters in this database (‘db1’), as well as previously named lineages from Domman *et al* 2017[7], and MLST sequence types according to the MLST scheme for *V. cholerae* by Octavia *et al* 2013[29]. Note that the numbering of PopPUNK clusters in this initial database (PP1, PP2, PP3, etc.) differs from the numbering in our final PopPUNK database described below (VC1, VC2, VC3, etc.); that is, PP1 in our initial database does not correspond to the same lineage as VC1 in our final database.

The reason why we only used the PopPUNK core distance ($\pi$), and not the accessory distance ($a$), to identify *V. cholerae* lineages in PopPUNK was that we found that for closely related *V. cholerae* lineages (e.g. 7PET, Gulf Coast, and MX-2), accessory distance showed a similar range of values within lineages as between lineages. This likely reflects frequent transfer of mobile genetic elements, such as genomic islands, plasmids and integrative conjugative elements, between *V. cholerae* lineages[147]).

***Final PopPUNK database for*** **V. cholerae** ***lineages.*** To ensure the PopPUNK database included all *V. cholerae* lineages in our dataset of 6014 high-quality genomes with curated metadata (see ***Global dataset of*** **V. cholerae** ***genomes and metadata*** above), we assigned the 6014 genome assemblies to PopPUNK clusters in the initial database of 60 clusters, using the ‘--serial --write_references’ options in the ‘poppunk_assign’ command in PopPUNK version 2.6.0. Of the 6014 genomes, 5191 (86%) were assigned to the 60 clusters in the initial PopPUNK database (‘db1’), and the other 823 genomes were identified as belonging to one or more novel clusters.

We then built a new PopPUNK database (‘db2’) containing the 148 isolates from Domman *et al* 2017[7] and these 823 isolates (i.e. 971 isolates in total), and the resultant database (‘db2’) contained 608 clusters and had a PopPUNK network score of 0.99 (slightly higher than the network score for db1, which was 0.89). The PopPUNK network score measures the quality of clustering and varies from 0 to 1, with higher scores indicating that clusters form cohesive groups and are well separated from each other. The Microreact project https://microreact.org/project/ucF3fxcmLGrB83hAHQMoGd-vcholeraedb2 shows a tree for the 971 isolates in db2, along with the PopPUNK clusters, previously named lineages from Domman *et al* 2017[7], MLST sequence types[29], and also assemblies based on Nanopore reads alone, or with alternative species names. This shows that in db2, like in db1, several PopPUNK lineages had one-to-one correspondence to previously named lineages from the literature (e.g. 7PET, Classical, MX-1, MX-2, MX-3, ELA-3, ELA-4, etc.). Some assemblies based on just Oxford Nanopore reads were placed in PopPUNK clusters by themselves, even though they were within a clade of 7PET isolates in the PopPUNK tree (see the Microreact project for db2 above). This seems likely due to the relatively high sequencing error rate in Nanopore reads. Near the root of the PopPUNK tree were PopPUNK lineages that included isolates that belong to the novel species *Vibrio tarriae*[51] (e.g. isolate 2016V-1018) and *Vibrio paracholerae*[51] (e.g. isolate EDC_716; see the Microreact project for db2: https://microreact.org/project/ucF3fxcmLGrB83hAHQMoGd-vcholeraedb2).

As mentioned above, our dataset of 6014 genomes only includes published genomes, so excludes unpublished genomes (and some recently published genomes) in public databases such as GenBank[113]. To investigate whether additional *V. cholerae* lineages are found among these unpublished genomes, we collected a dataset of as many publicly available *V. cholerae* genomes as possible: (i) 6585 *V. cholerae* assemblies from GenBank[113] (as of 23$^{rd}$ November 2023); (ii) 5965 *V. cholerae* assemblies that people have submitted as ‘analyses’ to the ENA (as of 24$^{th}$ November 2023); (iii) 1849 *V. cholerae* assemblies from PubMLST (as of 24$^{th}$ November 2023)[120]; and (iv) 5634 *V. cholerae* assemblies that form part of the ‘661K’ dataset assembled from ENA sequence reads by Blackwell *et al* 2021[121]. We filtered these assemblies using the same quality criteria as used for our dataset of high-quality published 6014 genomes (assembly size, GC content, number of contigs, classification as *V. cholerae* by Speciator; see above). This left a total of 19,358 assemblies: 6533 from GenBank, 5491 from the ENA, 1844 from PubMLST and 5490 from the 661K dataset. We assigned these 19,358 assemblies to lineages in our database of 608 lineages (‘db2’; see above), using the ‘--serial --write_references’ options in the ‘poppunk_assign’ command. Of the 19,358 assemblies, 13,653 (70.5%) were assigned to the 608 lineages, and the other 5705 were assigned to novel lineages.

We built a final PopPUNK database (‘db3’) based on 6631 isolates: the isolates in db2 and the 5705 isolates considered by PopPUNK as novel lineages (missing from db2), but excluding 45 assemblies that were based on just Oxford Nanopore reads (reads from Ekeng *et al* 2021 PMID:34143732). The resulting database (‘db3’) contained 1869 clusters and had a PopPUNK network score of 0.84 (https://microreact.org/project/vibriocholeraepoppunk). The numbers in the VC cluster names reflect how common the clusters were amongst the 6631 genomes used to create db3, e.g. VC1 (corresponding to 7PET) was the most common cluster, VC2 second most common, and so on.

***PopPUNK database for identifying large* V. cholerae *clades and closely related species.*** When we examined the phylogenetic tree that PopPUNK made of the database of the 1869 clusters (see https://microreact.org/project/vibriocholeraepoppunk), we noticed several distinct clades, including the ‘Phylocore Genome’ (PG) clade[53] that contains 7PET and closely related lineages such as Gulf Coast[7], MX-2[7], Classical, Sudan[13] and ELA-3[7]; and another large clade named the ‘VcD’ clade[23] which includes previously named lineages MX-1, ELA-1, and ELA-4 (see Fig. S2 in Domman *et al* 2017 PMID:29123068). We also identified a clade containing *V. paracholerae*[50], and a clade containing *V. tarriae*[51], which are two recently recognised species that are closely related to *V. cholerae*.

To create a PopPUNK database that could identify these larger clades, we partitioned the 6631 isolates used for our final PopPUNK database of lineages (‘db’) using a core ($\pi$) distance threshold of 0.0106 (‘poppunk --fit-model threshold --threshold 0.0106’). This threshold was chosen by trial-and-error because it was found to cluster closely related lineages (see Fig. S2 in Domman *et al* 2017 PMID:29123068) such as 7PET, Gulf Coast, MX-2, Sudan, Classical and ELA-3 into one ‘supercluster’. This resulted in identifying 614 ‘superclusters’.

Supercluster VCS1 (‘*V. cholerae* supercluster 1’) corresponded to the ‘Phylocore Genome’ (PG) clade[53] containing 7PET, Gulf Coast lineage[7], MX-2 lineage[7], Classical lineage, Sudan lineage[13] and ELA-3 lineage[7]; and VCS2 (and rarer superclusters VCS13, VCS93, VCS240, VCS246, VCS325, VCS328, VCS363, VCS447,VCS448, VCS504, VCS566, VCS585, VCS587, VCS603, VCS604) corresponding to the VcD clade[23]. The previously named lineage ELA-5[7] is in supercluster 7 and the previously named lineage MX-3[7] is in supercluster 267.

Some superclusters contained *V. cholerae* isolates that have been suggested to belong to the recently recognised species *V. paracholerae* and *V. tarriae*[50,51]. We then identified additional *V. paracholerae* and *V. tarriae* superclusters as follows. *V. tarriae* superclusters were taken as those that belonged to a clade that contained 9 previously identified *V. tarriae* isolates[51]. Similarly, *V. paracholerae* superclusters were taken as those that belonged to a clade that contained 13 previously identified *V. paracholerae* isolates[50] and an independent set of 197 *V. paracholerae* genomes identified by McGimpsey 2025[148].

The following superclusters correspond to *V. paracholerae* and *V. tarriae*: VCS3 (and rarer superclusters VCS33, VCS65, VCS85, VCS92, VCS124, VCS192, VCS201, VCS205, VCS229, VCS241, VCS258, VCS261, VCS263, VCS280, VCS373, VCS411, VCS435, VCS536, VCS547, VCS551, VCS555, VCS556, VCS563, VCS564, VCS580, VCS583, VCS593, VCS595) correspond to the *V. paracholerae* clade[50], and superclusters VCS147, VCS516, VCS590, VCS594, VCS596, VCS597 correspond to the *V. tarriae* clade[51] (see https://microreact.org/project/vibriocholeraepoppunk).

***Geno7PET classification scheme for 7PET sublineages.*** As input data for developing our SNP-based genotyping approach, we used a set of sequenced 2606 7PET isolates from around the world that had been gathered by Taylor-Brown *et al* 2023[38]. Of these, we found assemblies for 2572 isolates in our curated set of 6014 genomes (see above). We added in 20 sublineage AFR14/T14 isolates from Benamrouche *et al* 2022[40], taking assemblies from AllTheBacteria[149], and 6 sublineage AFR15/T15 isolates from Smith *et al* 2023[42], taking assemblies from our curated set of 6014 genomes (see above). This brought the total number of assemblies to (2572+20+6=) 2598.

To identify SNPs in the assemblies for the 2598 isolates, we ran snippy version 4.6.0 (Torsten Seemann, https://github.com/tseemann/snippy), using the --ctgs flag to simulate 250-bp single-end reads from each assembly, and map them to the N16961 7PET reference genome from Heidelberg *et al* 2000[62] (chromosome I NCBI accession AE003852.1 and chromosome II accession AE003853.1). In total there were 20,420 distinct SNP sites found in the 2598 assemblies (25-409 SNP sites per assembly), of which 6340 SNP sites were found in more than one assembly.

We next made a list of 7PET clades and sublineages for which we wished to identify discriminatory SNPs. Firstly, we included the three ‘waves’ of 7PET that have spread from the Bay of Bengal around the world since the 1960s[2]. Taylor-Brown *et al* 2023[38] clustered the isolates in their dataset using Bayesian Analysis of Population Structure (BAPS)[150] and found that their BAPS clusters 1 and 4 corresponded to wave 1; their BAPS clusters 2 and 6 to wave 2; and their BAPS clusters 5 and 8 to wave 3.

Secondly, we included major sublineages of 7PET described in the literature, namely ‘BD-1’ (also known as ‘Asian lineage 2’, which Taylor-Brown *et al* 2023[38] found to correspond to their BAPS cluster 3), ‘BD-2’ (‘Asian lineage 1’; BAPS cluster 5 in Taylor-Brown *et al*[38]), and an unnamed Asian sublineage (BAPS cluster 8 in Taylor-Brown *et al*[38]).

Thirdly, we included (sub)sublineages of BD-1 that have been found in Africa, namely, AFR9/T9, AFR10/T10, AFR11/T11, AFR12/T12, AFR13/T13, AFR14/T14 and AFR15/T15 (taking the curated sublineage information for isolates in Benamrouche *et al* 2022[40], Taylor-Brown *et al* 2023[38], and Smith *et al* 2023[42]).

Fourthly, we included the BAPS subclusters of BD-1 and BD-2 identified by Taylor-Brown *et al* 2023[38] (e.g. BAPS subclusters 3.1, 3.2, etc. within the BAPS cluster 3 that corresponded to BD-1).

To try to find discriminatory SNP sites associated with particular 7PET clades and sublineages, for each SNP site we calculated the Weir and Cockerham estimate of the $F_{ST}$ statistic (a measure of genetic differentiation between sublineages at the SNP site), using the ‘wc’ function in version 0.5-11 of the hierfstat R package[122]. Previous phylogenetic analyses by Mutreja *et al* 2011[2] and Weill *et al* 2017[35] showed that wave 1 isolates do not form a monophyletic clade, and that nor do wave 2 isolates, but that wave 3 is a monophyletic clade, as is the larger clade containing the union of waves 2 and 3. Therefore, we searched for discriminatory SNPs for wave 3, and for the larger (wave 2 + wave 3) clade. We identified discriminatory SNPs with high $F_{ST}$ values for wave 3 (14 SNPs with $F_{ST} \geq 0.98$), for the (wave 2 + wave 3) clade (37 SNPs with $F_{ST} \geq 0.98$), and for additional clades/sublineages (**Figure 3**; **Supplementary Table 4B**). In addition, we identified discriminatory SNPs for some combinations of BAPS subclusters: BAPS 5.19 + 5.20 (corresponding to BD-2a/2b[43] and very close relatives; 10 SNPs with $F_{ST} \geq 0.98$) and BAPS 5.19 + 5.20 + 5.22 (13 SNPs with $F_{ST} \geq 0.98$) (corresponding to BD-2a/2b[43] and some slightly more distant relatives; **Figure 3**; **Supplementary Table 4B**).

For the AFR14/T14 sublineage, we did not identify sufficient discriminatory SNPs enriched in the 20 AFR14/T14 isolates sequenced by Benamrouche *et al* 2022[40]. However, we realised that AFR14/T14 is a subclade of the BAPS subcluster 3.9 found in Asia that was identified by Taylor-Brown *et al* 2023[38], for which we were able to identify discriminatory SNPs. Thus, while we refer to these discriminatory SNPs as ‘AFR14/T14’ discriminatory SNPs, in fact they are discriminatory SNPs for a larger 7PET clade (i.e. including BAPS subcluster 3.9) that is also found in Asia (**Figure 3**). Similarly, for some of the other African sublineages (i.e. AFR9/T9, AFR10/T10, AFR12/T12, AFR13/T13, AFR14/T14, AFR15/T15), the discriminatory SNPs identify both the African sublineage and its very close relatives in Asia (**Figure 3**; **Supplementary Table 4B**).

***Algorithm for classifying 7PET assemblies to Geno7PET classes.*** We developed an algorithm to genotype a 7PET assembly by assigning it to our taxonomy of clades/sublineages (**Figure 3**), as follows. We first search the assembly using BLASTN[132] using a word size of 20 bp for the clade-specific allele at each SNP site (the base found at the discriminatory SNP site in the clade/sublineage, plus the 50 bp sequence found upstream and downstream of the SNP site in the N16961 reference genome). A clade/sublineage-specific allele is considered present in the assembly if it has a BLASTN match with 100% identity in the assembly. We consider that an assembly has the discriminatory SNPs of a particular 7PET clade if ≥50% of the clade-specific alleles are found (by BLASTN) to be present in the assembly. This gives an initial set of clade/sublineage classifications for the assembly (**Supplementary Figure 5**). Note that a small number (7 pairs) of the 307 discriminatory SNP sites are ≤50 bp apart in the N16961 reference genome (**Supplementary Table 4B**), meaning that our algorithm will miss these SNPs in genotypes where both closely linked variants occur together in an assembly.

Next, we traverse the classification tree (**Figure 3**) from the root downwards in a breadth-first search. If a node *n* (e.g. 3.1.2) is in the initial set of classifications, (i) we check that none of its siblings in the hierarchy (e.g. 3.1.1, 3.1.3, 3.1.4, or 3.1.5) are in the current classification set (if they are, the assembly is reported to be unclassifiable, as it may contain a mixture of sublineages); and (ii) we prune the initial set of classifications to remove any descendants of siblings of node *n* (e.g. descendants of 3.1.1, 3.1.3, 3.1.4, or 3.1.5), leaving a new pruned set of classifications.

Step (i) means that if the initial set of classifications contains two or more classifications at the same level (e.g. 3.1.1 and 3.1.2 in {1.1, 3.1, 3.1.1, 3.1.2, 3.1.1.1, 3.1.2.2}) then we judge it to be unclassifiable; in practice, we believe this occurs when the assembly contains a mixture of sublineages. Step (ii) means that if the initial set of classifications contains a particular class (e.g. 3.1.1) and another class that is not its direct descendant (e.g. 3.1.2.2 in {1.1., 3.1, 3.1.1, 3.1.1.1, 3.1.2.2}), then we assume that the assignment to the non-descendant class (3.1.2.2 here) was due to either sequencing errors or convergent mutations (homoplasy) at that SNP site, and we prune out the classification due to the non-descendant SNP site (e.g. prune out 3.1.2.2, leaving {1.1., 3.1, 3.1.1, 3.1.1.1} here).

Then, we traverse the classification tree (**Figure 3**) upwards, starting from the most precise classification (i.e. the class assigned that is at the greatest distance from the root in terms of number of edges) among the pruned set of classifications (e.g. if the pruned set is {1.1, 3.1, 3.1.1, 3.1.1.1}, then the most precise classification is 3.1.1.1). As we traverse the classification tree upwards from the most precise classification, we check that the pruned set includes one classification at each level of the classification tree between the most precise classification and the root. If it does not (e.g. if the pruned set is {1.1, 3.1.1.1}), the assembly is reported to be unclassifiable.

Lastly, we traverse the classification tree from the root downwards again. If a node *n* (e.g. 3.1.2) is in the pruned set of classifications, we check that one of its child nodes is also in the pruned set. If none of its child nodes is in the pruned set (e.g. if the pruned set is {1.1, 3.1, 3.1.2}), then we add its child node that ends with ‘.0’ (e.g. 3.1.2.0) to the pruned set, so that the final classification for the assembly is to the child node that ends with ‘.0’ (e.g. 3.1.2.0 here). Each of the nodes ending with .0 (e.g. 1.0, 2.0, 3.1.0, 3.1.1.0, 3.1.2.0, etc.) corresponds to a paraphyletic or polyphyletic group of isolates that lack discriminatory SNPs that distinguish them from their parents or siblings in the classification tree.

***Including* Vibrio cholerae *in the Pathogenwatch platform.*** For selected species, Pathogenwatch (https://pathogen.watch) provides support for building neighbour-joining trees based on pairwise core genome SNP distances of user-selected genomes. Core genome sequences for *V. cholerae* were identified based on a set of 17 assemblies, chosen because they had relatively complete and high-quality assemblies, based on the assemblies’ N50 and size, and on the expected size of the *V. cholerae* genome (~4.0 Mb[62]). Since the pandemic lineage (7PET lineage) is the lineage of greatest medical importance, the 17 assemblies were chosen to represent the three waves in which 7PET spread from the Bay of Bengal worldwide since the 1960s[2], as well as 13 described inter-continental transmission events of 7PET since 1970[21,35] (**Supplementary Table 10**). Although the main goal was to identify the core genome regions of 7PET, two assemblies representing non-pandemic *V. cholerae* lineages were also included, one from seawater as a representative of the natural environment and one from sewage as a human-associated environment (**Supplementary Table 10**). These 17 genomes were used to identify *V. cholerae* core genome regions (see below), which are used within Pathogenwatch’s tree-building pipeline.

To identify the core genome regions shared by the 17 genomes, we used the pangenome analysis tool Roary[151]. The members of each core gene family found by Roary were then aligned using MAFFT[152]. The gene family alignments were post-processed as described in the Pathogenwatch documentation at https://cgps.gitbook.io/pathogenwatch/technical-descriptions-of-analysis-tools/trees-clustering-and-context-search/core-genome-tree/core-assignment. Briefly, a representative for each gene family was selected by choosing the family member with the fewest differences to the others on average, and these representatives were used as TBLASTN[132] queries to search against the 17 genomes. Gene families that lacked a complete TBLASTN match (with 100% coverage) in some of the 17 genomes, or that had multiple matches in one or more of the 17 genomes, were discarded. If two or more gene families overlapped in their coordinates in one of the 17 genomes, those gene families were merged into a single, contiguous pseudo-sequence. These steps were then repeated (selecting representatives, TBLASTN, and discarding some families) until no more families were fused or discarded.

The final resulting set of core genome sequences contained 2736 contigs that had a combined length of 3,075,173 bp (corresponding to approximately 77% of a typical 4.0 Mb *V. cholerae* genome). To build a phylogenetic tree for a collection of user-selected genomes, Pathogenwatch uses BLAST[132] to find matches to these 2736 core genome sequences in the user-selected genomes, and based on the matches it calculates pairwise single nucleotide polymorphism (SNP) distances between the genomes, and these distances are used to build a neighbour-joining tree (see https://cgps.gitbook.io/pathogenwatch/technical-descriptions-of-analysis-tools/trees-clustering-and-context-search/core-genome-tree for more details).

***Predicting AMR genes/mutations and AMR phenotypes.*** We curated a list of antimicrobial resistance (AMR) genes and mutations (alleles) in *V. cholerae* (**Supplementary Table 6A**; https://github.com/pathogenwatch-oss/amr-libraries/blob/main/666.toml), consisting of AMR genes/alleles that are described in the literature as present in a *V. cholerae* isolate’s genome, or which we predicted in a *V. cholerae* genome using abricate version 1.0.1 (Seemann T., https://github.com/tseemann/abricate) using the NCBI AMRFinderPlus database[129]. In the case of a AMR gene/allele described in the literature as present in a *V. cholerae* isolate’s genome, we obtained its sequence using one of three approaches: (i) we obtained the coding sequences of the gene in that *V. cholerae* isolate from Biocyc[134]; or (ii) if the isolate was not present in Biocyc, we ran abricate version 1.0.1 (Seemann T., https://github.com/tseemann/abricate) using the NCBI AMRFinderPlus database[129] on the isolate’s genome assembly, to find its coordinates in the assembly, and cut out the DNA sequence using bedtools version 2.29.0[153]; or (iii) if abricate did not find the gene in the isolate’s genome, we searched the NCBI Protein database for homologous protein sequences with the same name (e.g. ‘aac(6')-Ib-cr’), and used a homologous protein as a TBLASTN[132] query to find its approximate coordinates in the *V. cholerae* isolate’s genome; the exact coordinates of the coding region were then identified in the genome assembly by using NCBI ORFfinder (https://www.ncbi.nlm.nih.gov/orffinder/) and the coding region was cut out using bedtools[153]. Note that in some cases, an AMR gene was described in the literature as present in a *V. cholerae* isolate’s genome, but upon further investigation we found that it was likely a false positive due to a partial sequence match of low percent identity; we did not include such genes in our curated AMR gene/mutation library.

Alleles that were ≤98% identical at the amino acid level (e.g. *tet(A)* and *tet(A2)*) were kept separate in our set of AMR mutations (alleles). Several *V. cholerae* AMR genes listed by Weill *et al* 2017[35] (*blaCTX-M-2, blaCTX-M-15*, *blaCTX-M-25*) were already found in Pathogenwatch’s library of Gram negative extended-spectrum beta-lactamases (ESBLs), so we did not add them to our curated *V. cholerae* AMR gene set.

***Predicting serogroup.*** Our Vista tool also predicts serogroups of *V. cholerae* isolates, which are determined by its O-antigen biosynthetic gene cluster, a multi-gene locus[19]. An isolate is predicted to have serogroup O1 if its genome contains a BLASTN[132] match with *E*-value ≤1e-20 to the DNA sequence of the *rfbV* gene[135] (ORF *VC_0259*) from the O-antigen cluster of the N16961 reference strain[62] (which has serogroup O1). Similarly, an isolate is predicted to have serogroup O139 if its genome contains a BLASTN match with *E*-value ≤1e-20 to the DNA sequence of the *wbfZ* gene[136,137] (ORF ENSB:fHMmgWPY5zpA-Ou from Ensembl Bacteria[154]) from the O-antigen cluster of strain MO10 (which has serogroup O139). For both *rfbV and wbfZ*, the BLAST match regions must lack any frameshifts or premature stop codons. If Vista does not predict an isolate to have either serogroup O1 or O139, it reports its predicted serogroup as ‘non-O1/O139’.

***Visualisations.*** The geographic distribution of isolates was plotted in R using ggplot2 version 3.5.1[144], sf version 1.0.22[145], rnaturalearth version 1.1.0[146], and rnaturalearthdata version 1.0.0[155].
